# A human–mouse cell atlas reveals conserved and divergent programs of early brain development recapitulated in organoids

**DOI:** 10.64898/2026.12.28.777022

**Authors:** Zhisong He, Seungyoon Lee, Ine Marie Esbensen, Barbara Treutlein

## Abstract

Mice are the most widely used mammalian model system to study human central nervous system (CNS) development. However, how well mice recapitulate the cellular and molecular processes, heterogeneity and dynamics of human CNS development remains incompletely characterized and quantified. Here, we integrate 13 single-cell/nucleus RNA sequencing (scRNA-seq) datasets, which cover early CNS development of both human and mouse, into an integrated atlas of 2.75 million cells. We align the early CNS developmental timelines of the two species, and find that cell type compositions and transcriptomic profiles of the two species are overall conserved. Interestingly, almost half of the differentially expressed genes between the two species also show strong dataset variations. With this variation controlled, we report 4,118 robust differentially expressed genes between human and mouse, which are enriched for housekeeping functions including proteasomal and mitochondrial components. We also find that the telencephalon is the most transcriptomically divergent region of the CNS between the two species. We project scRNA-seq data of neural organoids derived from human and mouse pluripotent stem cells (PSCs) onto the integrated atlas, and show that neural organoids recapitulate the species difference between human and mouse. Meanwhile, cells in human neural organoids also present different molecular signatures from their primary counterparts, which affect largely different gene programs from the species differences. Our study provides a framework for cross-species integration and analysis, and a reference for evaluating *in vivo* and *in vitro* models of human CNS development.

## Introduction

The central nervous system (CNS) in humans, which mainly comprises the brain and spinal cord, develops through a highly orchestrated process. Along the rostral-caudal axis of the neural tube, neural progenitors are specified into distinct regional identities, expand, and sequentially give rise to different neurons and glial cells. Understanding this process in humans is not only essential for understanding the establishment and functions of our CNS, but also the developmental origin of many neurological and psychiatric disorders. However, studying human CNS development directly is challenging. The access to primary human tissue, especially from early developmental stages, is very limited and subject to technical, ethical and legal constraints. It also only provides snapshots of development, while experimental manipulations such as genetic perturbation are impossible *in vivo*. Therefore, much of our knowledge about the mechanisms of human CNS development relies on non-human model systems.

Mouse is the most widely used mammalian model system to study CNS development. The general sequence of CNS development, including regionalization, neurogenesis and gliogenesis, is conserved between mouse and human^1^, while there are rich genetic toolkits available for mice, which also have a shorter generation time. However, the human and mouse CNS also differ substantially. The human brain is much larger, with an expanded neocortex, and takes much longer time to develop. It is also reported to be influenced by human-specific genes and changes in gene regulatory machinery^2,3^. Even in the spinal cord, which is considered to be relatively conserved, human-specific features have also been observed and reported^4^. Such differences can potentially limit the translatability of findings from mouse models to humans. It is therefore crucial to know to which extent, and where in the CNS, the mouse can faithfully represent human CNS development.

Single-cell transcriptomic data have been generated for the developing CNS of both human and mouse, covering different brain regions and the spinal cord^4–16^. However, comparisons between the two species have so far mostly focused on individual regions, such as the neocortex^3^, hypothalamus^17^, midbrain^18^, cerebellum^14^ and spinal cord^4^. Recently, ANTIPODE^19^ integrated single-cell RNA-sequencing (scRNA-seq) data of the developing human, macaque and mouse brains, which provides the first integrative view of homologous cell types and their transcriptomic divergence across different brain regions. By combining datasets from different studies, it achieved comprehensive coverage of brain regions and developmental time points. However, there are still aspects that remain to be addressed. For instance, the spinal cord, an essential part of the CNS, was not included. Furthermore, when datasets from different studies are integrated, species is inevitably confounded with datasets, as most datasets only profile one species with its own regional coverage, sampling scheme and experimental protocol, and this cannot be mitigated by uniform data reprocessing. Therefore, it remains an open question how much of the observed species differences could be attributed by differences between datasets. Finally, no framework was provided to project new data onto the integrated atlas, which limits its use as a reference resource, for instance, to compare other datasets and model systems in the context of the developing CNS *in vivo*.

Nowadays, the human neural organoid system is gaining increasing attention as an alternative model system to study human CNS development. Human neural organoids derived from pluripotent stem cells recapitulate many aspects of early brain development in a human genetic background^20,21^. They are accessible, scalable, and applicable to a rich set of genetic toolkits. As organoids can be generated from stem cells of different species, they have also been used to study evolution of brains. Comparisons of human neural organoids with those of chimpanzees and other apes revealed human-specific features of brain development^22–25^. However, the neural organoid system also has reported limitations, including elevated cellular stress and altered metabolic programs^21,26^, lack of maturity^21^, and their composition variability across samples and protocols^21,22^. So far, there is no comprehensive and quantitative assessment of how much neural organoids recapitulate *in vivo* species differences, nor how the differences between organoids and primary tissue relate to species differences. The mouse and human neural organoids, as two different systems to model human early CNS development, each has its own advantages and limitations. Choosing the one that better serves the aims of a study is important. However, without quantitative evaluation, there is little basis for the choice.

Here, we present an integrated transcriptomic cell atlas of the early developing human and mouse CNS, comprising 2.75 million cells from nine human and four mouse scRNA-seq datasets that cover different brain regions and the spinal cord. We developed a new pipeline to perform the cross-species integration, which includes cell type and batch label refinement, scANCVI with novel adaptations to the widely used scANVI model^27^, and the mosaic kNN integration approach which extends the classical BBKNN integration approach^28^. We aligned human and mouse early CNS development into four matched stages, and found that the cell type composition and the overall transcriptomic profiles of the early developing CNS are largely conserved between the two species. By contrasting species differences with differences between datasets, we identified 4,118 robust differentially expressed genes between the two species. These genes highlight telencephalon as the most divergent CNS region. Projecting human^21^ and mouse neural organoids^29^ onto the atlas showed that organoids recapitulate the human-mouse differences of the primary developing CNS. Differences between organoids and primary tissue mostly affected different genes than species differences. Together, our atlas provides a reference to evaluate *in vivo* and *in vitro* models of human CNS development, and a quantitative basis for deciding which processes to study using the mouse or neural organoid as the preferred system for human early CNS development.

## Results

### Reconstruction of an integrated cell atlas of the early developing human and mouse CNS

To build a joint integrated transcriptomic cell atlas of early central nervous system (CNS) development in human and mouse, we collected published single-cell RNA-sequencing (scRNA-seq) data of the developing human and mouse CNS. For human developing CNS, we included nine datasets covering different brain regions and spinal cord in the first trimester (4– 12 post-conception weeks (PCW))^4–12^. For mice, we collected four datasets covering early embryo, brains and spinal cord from gastrulation (embryonic day (E)7) to late gestation (E18.5)^13–16^ (Fig. 1A-B, Supplementary Fig. 1 and Supplementary Table 1). After consistent preprocessing and quality control, the atlas contains 2,270,959 human cells from 101 individuals and 476,521 mouse cells from 77 individuals.

**Fig. 1.**
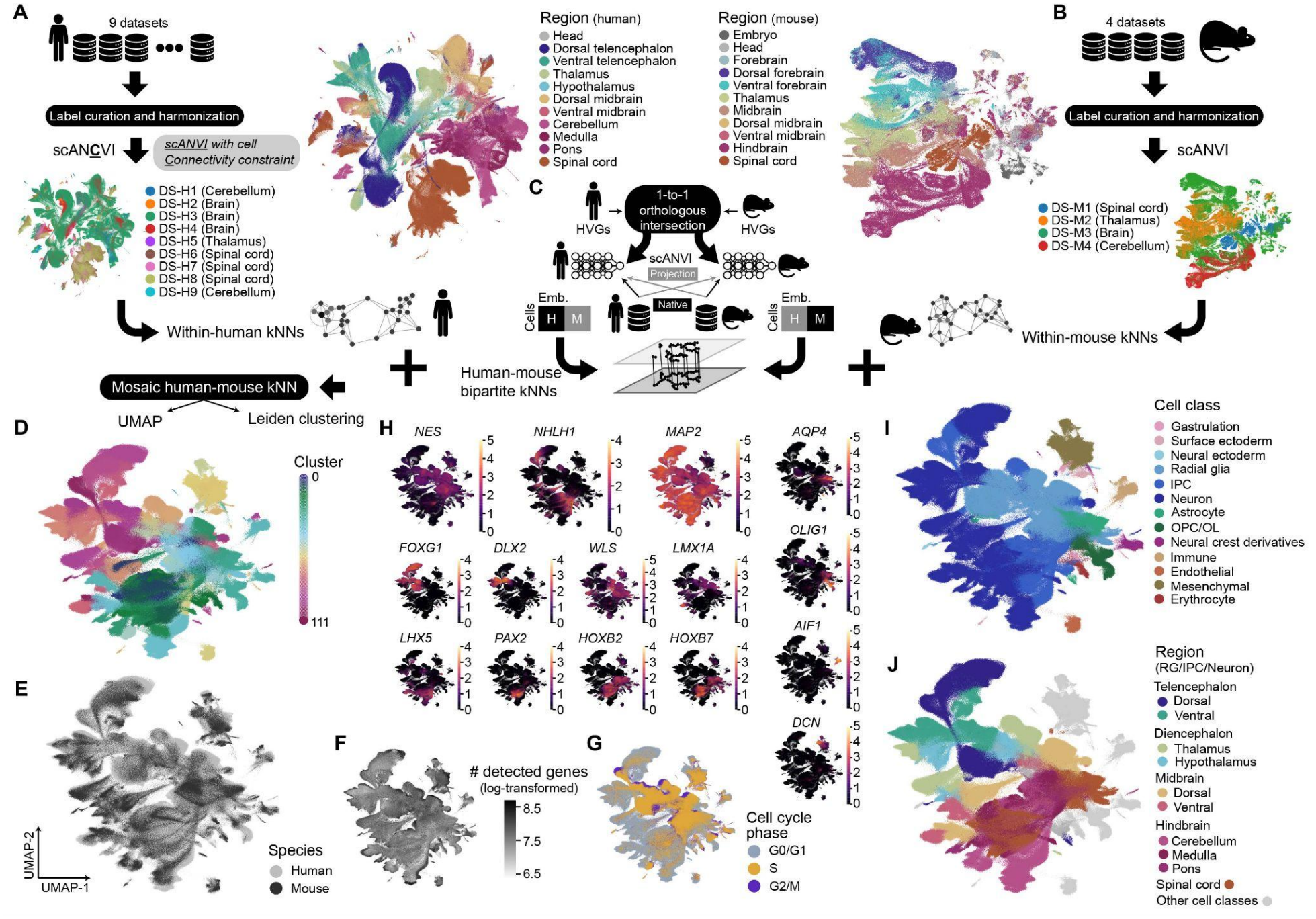
An integrated transcriptomic cell atlas of the early developing human and mouse CNS. (A) Integration of nine human scRNA-seq datasets. UMAP embeddings of the human atlas are colored by dataset (bottom) and harmonized regional label (top). (B) Integration of four mouse scRNA-seq datasets. UMAP embeddings of the mouse atlas are colored by dataset (bottom) and harmonized regional label (top). (C) Schematic of the mosaic kNN (MKNN) integration. (D–H) UMAP embedding of the integrated atlas (n = 2,747,480 cells), colored by Leiden cluster (D, 112 clusters), species (E), number of detected genes per cell (F), cell cycle phase (G), and expression of canonical cell class and regional markers (H). (I-J) UMAP embeddings, colored by annotated cell class (I) and assigned CNS regions for radial glia (RG), intermediate progenitor cells (IPCs), neurons and astrocytes (J).

The cell type annotations of the original studies differ in resolution, nomenclature and the regional information they include. Therefore, we developed a pipeline to harmonize the cell type labels (STAR Methods), and applied it to human and mouse datasets separately. In brief, we selected the largest dataset per species (DS-H3 for human, DS-M3 for mouse) as the representative landmark. For the human landmark dataset, we refined the regional and cell class labels using reference similarity spectrum (RSS)-based representation and k-nearest neighbor (kNN)-based denoising^21,22^, and used the concatenation of the two labels as the cell type label per cell. For the mouse landmark data, the author-provided cell type annotation was used directly. We then transferred these labels to the other datasets of the same species by reference mapping with the scANVI models trained on the two landmark datasets ^27,30^. For the spinal cord cells, the transferred regional labels were discarded and replaced by spinal cord (Supplementary Fig. 1). This gave cell type labels that are comparable across datasets within each species.

When integrating independent datasets, especially datasets covering distinct CNS regions, batch labels potentially confound with regional identity. Indeed, we observed spinal cord cells wrongly merged with hindbrain (medullary) cells in an initial attempt with scVI^31^ using individuals as the batch (Supplementary Fig. 1). To reduce the over-integration, we introduced fabricated batch labels. We paired individuals of similar developmental age whose profiled regions did not overlap. Each fabricated batch combined cells from samples representing two different CNS regions (Supplementary Fig. 1; STAR Methods). As a result, batches no longer coincided strictly with single regions, so that the model was discouraged from removing regional differences as batch effects. Integration with fabricated batches improved the bio-conservation metrics while largely retaining batch correction performance (Supplementary Fig. 2).

We further developed scANCVI (single-cell ANnotation with Connectivity using Variational Inference), an extension of scANVI^27^ (STAR Methods). scANCVI adds a graph Laplacian loss to the training objective. The loss is applied to neighboring cell pairs of each sample on per-sample principal component (PC) or diffusion component space. It encourages neighboring cell pairs within a sample to remain close in the integrated latent space.

Next, we applied scVI, scANVI and scANCVI to the human and mouse datasets separately, with principal component analysis (PCA) as the un-integrated baseline (Supplementary Fig. 2). To evaluate the resulting latent representations without depending on the curated labels which were also used in the label-aware integration methods, we firstly used snapseed^21^ with the curated hierarchical cell type and marker annotation to generate an independent automatic cell type label per cell (STAR Methods). The scIB benchmarking metrics^32^ were then applied to compare the integration performance (Supplementary Fig. 2). On the human data, scANCVI with fabricated batches gave the best overall performance among the tested approaches (Fig. 1A). On the mouse data, which come from fewer and more homogeneous datasets, scANVI with fabricated batches performed best and was used for the mouse representation (Fig. 1B).

With the human and mouse datasets integrated into two separated atlases, we explored different strategies to further integrate human and mouse data together. Typically, this is done by reconstructing a single shared embedding for cells from both species, where cells from the two species are preferentially mixed. Here, we proposed an alternative strategy, the mosaic kNN (MKNN) approach, which extends BBKNN^28^, a classical integration approach for scRNA-seq data which enforces balanced amounts of within-batch and cross-batch neighborhoods. While BBKNN defines within-batch and cross-batch neighborhoods with a single shared embedding, MKNN incorporates within-batch and cross-batch neighborhoods which are based on different embeddings. Therefore, it allows using different embeddings for within-batch neighborhoods of different batches as well as cross-batch neighborhoods. With this flexibility, we can combine the best-performed latent representations for human and mouse data separately that we identified before, coupled with a third embedding with which the bipartite kNN graph connects cells of the same cell type in the two species. Therefore, instead of using the scIB metrics, we performed reciprocal weighted kNN-based label transfer of the snapseed-based automatic cell type labels between the human and mouse atlases given different human-mouse joint embeddings for comparison. We trained ANTIPODE^19^ with the union of the human-mouse highly variable genes (union HVGs) with one-to-one orthologs, DiagVI with the union HVGs and orthologue information as the feature graph. We also developed the reciprocal projection approach with scANVI and scANCVI models, by firstly training models with the intersections (intersection HVGs) or union HVGs in humans and mice with one-to-one orthologs on each species separately, followed by projecting each species’ data into the other species’ model and concatenating the native and projected latent representations into a joint representation. Benchmarking performance of those models in label transfer accuracy suggested that the reciprocal projection with scANVI models on intersection HVGs performed the best (Supplementary Fig. 3), and was then used to build the bipartite human-mouse kNN graph (k=50, Fig. 1C). The within- and cross-species neighbors of each cell were then merged into the MKNN graph with 100 neighbors per cell (Fig. 1C).

The MKNN graph was used to generate the UMAP representation of the integrated human-mouse atlas and perform Leiden clustering (resolution = 5), resulting in 112 cell clusters (Fig. 1D). Cells of both species were well mixed (Fig. 1E), with no obvious structure related to the number of detected genes per cell (Fig. 1F), and it separated proliferating progenitors by cell cycle phase (Fig. 1G). We annotated the 112 cell clusters into 13 cell classes using canonical markers (Fig. 1H-I; Supplementary Fig. 3). We assigned radial glia (RG), intermediate progenitor cell (IPC), neuron and astrocyte clusters to ten CNS regions based on the enrichment of the harmonized regional labels of the original datasets (Fig. 1J), which are also supported by the canonical regional marker expressions (Supplementary Fig. 3). Together, the integrated atlas gives a joint, harmonized reference of 2.75 million cells for the first-trimester human and the prenatal mouse CNS.

### Alignment of human and mouse developmental stages reveals conserved developmental progression

While the development of human and mouse CNS proceed on very different timescales, they showed similar progressions of cell class composition over time (Fig. 2A-B). At the earliest time points, mouse samples were dominated by gastrulation cells (E7), and later on at E8, stem cells of different germ layers and early progenitors (e.g. surface and neural ectoderm, neural crest) appeared. At E9, the mouse samples started to be dominated by RG and mesenchymal cells, similar to the human samples at 4–5 PCW. These were followed by expansion of IPCs and neurons in both species. At the latest time points (≥9 PCW in humans, ≥E16 in mice), glial cells including astrocytes and oligodendrocyte precursor cell / oligodendrocyte (OPC/OL) became more substantial.

**Fig. 2.**
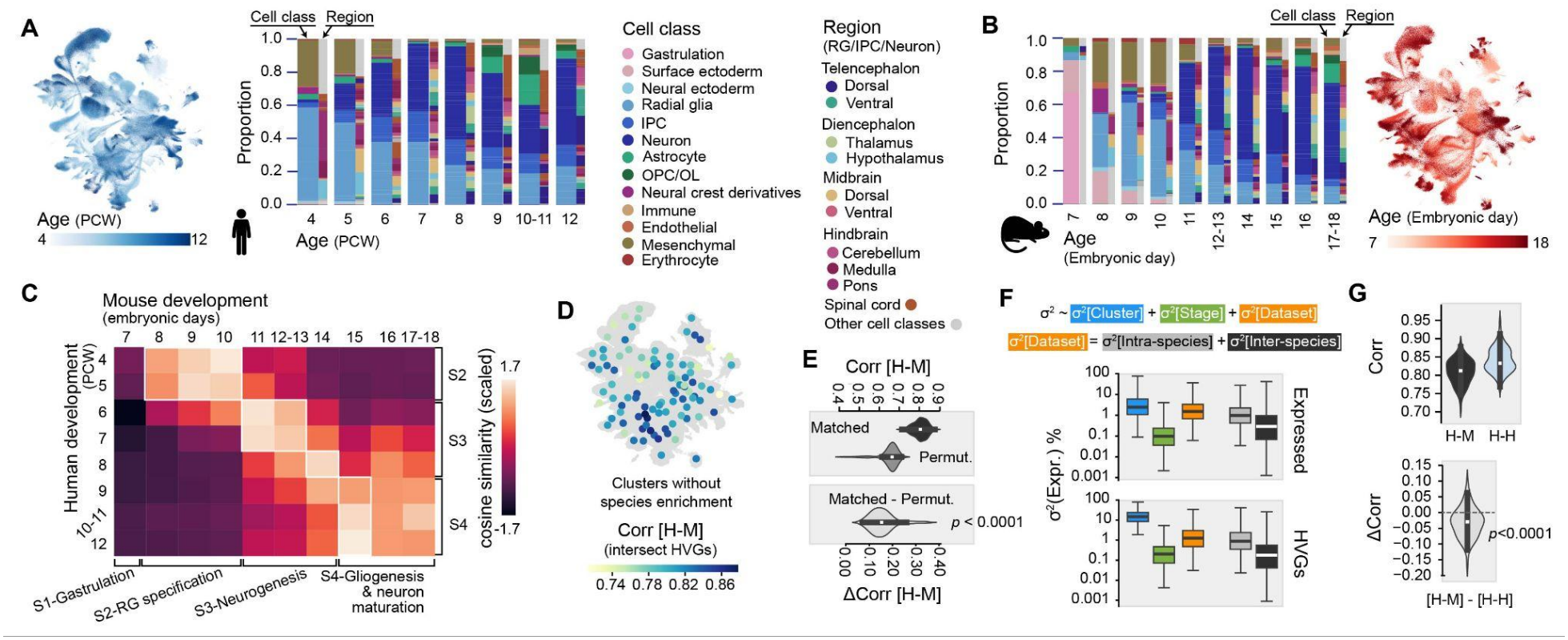
Human and mouse CNS development show aligned developmental stages and conserved cell type composition and transcriptomic profiles. (A-B) Cell composition over developmental time in human (A) and mouse (B). UMAP embeddings show cells colored by age. For each time point, the stacked bars show the proportions of cell clusters. For each time point in each species, clusters are colored by cell classes (left) and assigned CNS regions (right). (C) Heatmap of the scaled cosine similarity between human (rows) and mouse (columns) time points. Boxes and brackets mark the four aligned developmental stages. (D) Spearman correlation between the average human and mouse expression profiles across intersection HVGs for each of the 99 clusters shared by both species without species enrichment. Dots mark cluster centroids in the UMAP embedding. (E) Distributions of the human–mouse correlations of matched clusters and of randomly paired human and mouse clusters (Permut.) (top), and the difference between matched and permuted correlations (bottom). The p-value is based on the Wilcoxon signed rank test. (F) Variance decomposition of gene expression into contributions of cell cluster, developmental stage and dataset, with the dataset term further split into within-species (intra-species) and between-species (inter-species) components. Box plots show the percentage of variance explained per gene, for all 12,395 expressed genes (top) and intersection HVGs (bottom; n = 1,666). (G) Distributions of the per-cluster transcriptomic correlations between human and mouse (H–M) and between different human datasets (H–H) (top); and that of the per-cluster difference between H–M and H–H correlations (bottom). The p-value is based on the Wilcoxon signed-rank test (n = 70 clusters).

To align the timelines quantitatively, we represented each human and mouse time point by its composition across the 112 clusters, and computed the cosine similarity between all pairs of human and mouse time points (Fig. 2C). The similarity matrix showed a clear diagonal and grouped the time points into four stages: gastrulation (S1), RG specification (S2), neurogenesis (S3), gliogenesis and neuron maturation (S4). We only observed S1 in mice, as human samples earlier than 4 PCW are not available in the integrated atlas. The same alignment was obtained when the cluster composition of each individual was first corrected for dataset effects with a multinomial logistic regression, and remained largely consistent when the analysis was repeated separately for each brain region (Supplementary Fig. 4). This suggests that the developmental timing of the different CNS regions is synchronized in the two species.

With matched stages, we next asked whether there is any species-specific cell population during the early brain development. To account for differences in the regions and time points sampled by each dataset, we tested for species enrichment in each cluster in two steps (STAR Methods). First, we excluded datasets that were depleted in the cluster. Second, we required the enrichment to hold when any one of the remaining datasets was left out (|log2 odds ratio| > 1 in every leave-one-dataset-out iteration). Clusters with cells from only one dataset in one of the species could not be evaluated by the leave-one-dataset-out procedure and were therefore considered as showing no confident species enrichment. We identified five cell clusters with enrichment in one species (Supplementary Fig. 5). The mouse-enriched cell clusters include the gastrulation cells with no matched time point in the human data; and two clusters representing late thalamic neurons mostly from ≥E15, which are projected to be older than the human thalamic samples. One human-enriched cell cluster likely represented a later spinal cord RG population that the mouse spinal cord dataset does not cover (Supplementary Fig. 5). Cells in the other human-enriched cell cluster carried a higher fraction of ribosomal protein transcripts, which implies metabolic state difference that is likely a technical artifact (Supplementary Fig. 5). Overall, the cell type composition of the early developing CNS is conserved between human and mouse.

Next, we compared the transcriptomic profiles of the matched cell populations between the two species. For each of the 99 clusters that contained cells of both species and were not flagged as potentially species-enriched, we computed the Spearman correlation between the average human and mouse expression profiles across intersection HVGs (Fig. 2D). Correlations were high across all clusters (median *r*=0.81, Fig. 2D-E), significantly higher than for randomly paired human and mouse clusters (Wilcoxon signed rank test, P < 0.0001; Fig. 2E).

To systematically quantify the contribution of different sources in gene expression variation, we decomposed the expression variance of 12,395 genes detected in at least 1% of the cells of either species using a linear model, into contributions from cell cluster, developmental stage and dataset, where the dataset term was further split into between-species and within-species components (Fig. 2F, STAR Methods). Cell clusters explained the largest share of variance (median 2.4% across all expressed genes, and 14.8% for intersection HVGs). Species explained a small share (median 0.29%), which was lower than the variance explained by dataset differences within a species (median 1.0%). Taken together, once developmental stages are aligned, both the cell type composition and the overall transcriptomic profiles of the early developing CNS are largely conserved between human and mouse. Differences between datasets of the same species are at least as large as differences between species.

Nevertheless, when we compared cross-species transcriptomic profile correlations with the correlations between different human datasets, we observed significantly lower human-mouse correlations (Fig. 2G; paired Wilcoxon test, P < 0.0001). Furthermore, the cross-species and within-human correlations were not correlated across clusters (Spearman ρ = −0.03). This result suggested that cell clusters with low human-human correlation, which more likely reflects technical variation between studies, were not the same clusters that differed most between species. This implied the biological differences between the two species, which are yet to be characterized.

### Cluster-matched differential expression analysis between human and mouse identified species-divergent biological programs

In order to identify differentially expressed genes (DEGs) between human and mouse, we applied the differential expression (DE) analysis we have previously developed^21,22^ with adaptations (Fig. 3A; STAR Methods). In brief, for each gene, we fitted a linear model of its expression in cells, with cell cluster, stage, species and a species-by-cluster interaction included as independent variables. Here, we introduced an L2-regularization to the interaction terms to stabilize the estimates of cluster-specific species effects, particularly for clusters with few cells. The species difference in a given cluster is then the sum of the species main-effect coefficient and the corresponding interaction coefficient. Next, the model was compared to a reduced model without any species-relevant terms using the ratio of their residual sums of squares, each normalized by its degrees of freedom. This ratio was converted to a p-value using the F-distribution, and used to screen for genes whose expression is substantially better explained when species is considered. Furthermore, we fitted a third model, where the species labels were replaced by datasets. We then computed for each gene the ratio between the variance explained by species and the variance explained by datasets.

**Fig. 3.**
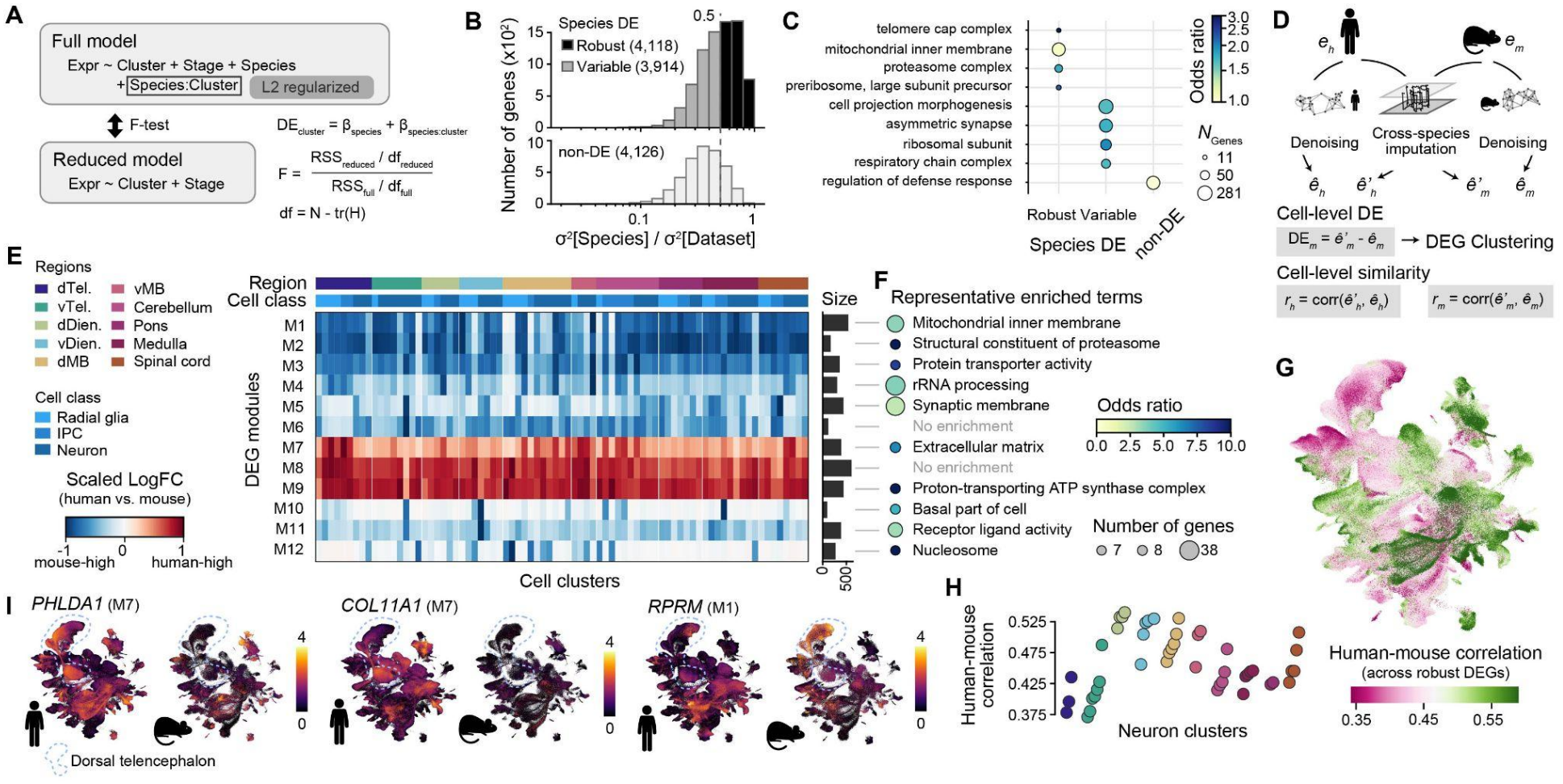
Cluster-matched differential expression analysis identifies species-divergent programs. (A) Schematic of the differential expression (DE) test based on linear regression with L2-regularization. RSS -residual sum of squares; df -effective degrees of freedom; N -number of cells; H -hat matrix of the regularized model. (B) Distribution of the ratio between the variance explained by species and the variance explained by dataset for species DEGs (top) and non-DEGs (bottom). DEGs with a ratio above 0.5 (dashed line) were classified as robust DEGs, the others as variable DEGs. (C) Dot plot shows the representative Gene Ontology (GO) terms enriched in robust DEGs, variable DEGs and non-DEGs. (D) Schematic of the cell-level DE effect size estimation. (E) Heatmap of the average human-mouse differences (scaled log-transformed fold change) of the 12 DEG modules (rows) across neural cell clusters (columns). The side bars on top show the assigned region and cell class per cluster. The bar plot on the right shows module sizes. dTel., dorsal telencephalon; vTel., ventral telencephalon; dDien., dorsal diencephalon; vDien., ventral diencephalon; dMB, dorsal midbrain; vMB, ventral midbrain. (F) Representative GO terms enriched in each DEG module. The dots are colored by odds ratio, with sizes representing the number of genes. (G) UMAP embedding colored by the cell-level human-mouse correlation across robust DEGs. (H) Average human-mouse correlation of neuron clusters, colored by region. (I) UMAP embedding, colored by the expression of PHLDA1, COL11A1 and RPRM in human (left) and mouse (right) cells. Dashed lines outline the dorsal telencephalon cells.

We applied this strategy to the 2,337,066 radial glia, IPCs and neurons of the atlas and tested 12,158 genes detected in at least 1% of the neural cells of either species. In total, 8,032 genes were differentially expressed between human and mouse (Bonferroni-adjusted P < 0.01, Supplementary Table 2). However, many of these DEGs also varied strongly between datasets of the same species. Using a species-to-dataset variance ratio above 0.5 as the threshold, we classified 4,118 DEGs as robust and 3,914 as variable (Fig. 3B). Robust and variable DEGs were enriched in different biological processes (Fig. 3C; Supplementary Table 2). With the hypothesis that the variable DEGs are likely sensitive to technical and experimental differences between studies, we only considered the robust DEGs for further analysis.

Next, we characterized how species differences are distributed across cells. We estimated species differences at the level of single cells with kNN-based imputation (Fig. 3D, STAR Methods). For each cell, we imputed the matched expression profile from its neighbors of the other species in the bipartite kNN graph. We also denoised the cell’s own profile from its neighbors of the same species. The difference between the two is a cell-level estimate of the human-mouse difference. For each cell, the correlation between its denoised and cross-species imputed profiles across the robust DEGs gives a cell-level measure of human-mouse transcriptomic similarity. These imputation-based human-mouse differences averaged per cell cluster show strong similarities with the cluster-level species effects estimated by the linear model (Supplementary Fig. 6).

Based on the cell-level DE patterns across mouse cells, we clustered the robust DEGs into 12 DEG modules with sizes between 95 and 609 genes (Fig. 3E; Supplementary Fig. 6). Different DEG modules differed in both the direction and the cell type specificity of their species differences (Fig. 3E), and showed enrichment in different biological processes and functions (Fig. 3F; Supplementary Fig. 6). Most of the enriched terms represent house-keeping functions, metabolism, and structural components.

Interestingly, when comparing the human-mouse transcriptomic similarity across cells, we observed a clear, region-relevant pattern (Fig. 3G). As expected, the gastrulation cluster, which has no human counterpart in the atlas, had the lowest similarity. Meanwhile, among the neural populations, dorsal and ventral telencephalon stood out as the most divergent CNS regions between human and mouse (Fig. 3G-H). In contrast, neurons of the diencephalon and midbrain were the most similar. The low similarity of telencephalon was reproduced when the analysis was restricted to one whole-brain dataset per species (Supplementary Fig. 6), indicating that it was not driven by differences between datasets.

Among the DEG modules, the M7 module, in which the genes show functional enrichment of the extracellular matrix, showed human-high expression in dorsal telencephalon. Among them, *PHLDA1* and *COL11A1* were two examples with strongly human-biased expression in the dorsal telencephalon (Fig. 3I). On the other hand, *RPRM* (M1 module) was expressed more highly in mouse dorsal telencephalic cells than in their human counterparts (Fig. 3I). Overall, species differences in the early developing CNS are heterogeneous across regions and cell types, and the telencephalon is the most transcriptionally distinct region between human and mouse.

### Mapping human and mouse neural organoids to the atlas highlights recapitulation of species differences by neural organoids

Neural organoids derived from pluripotent stem cells are increasingly used to model human-specific features of brain development^22–24^. We asked how well neural organoids can reproduce the observed human-mouse transcriptomic differences during early brain development. To answer this question, we firstly collected previously published scRNA-seq data collections of human and mouse neural organoids. For humans, we collected the Human Neural Organoid Cell Atlas (HNOCA) data^21^, which comprises 1.77 million cells from 36 datasets and 26 protocols. For mice, we used a recently published scRNA-seq atlas of mouse neural organoids (MNO)^29^, which comprises 54,598 cells from cerebral, cortical, thalamic, midbrain and cerebellar organoids between day 14 and day 30 of differentiation.

Next, we established a reference mapping pipeline, which allows projecting scRNA-seq data of human and mouse neural organoids onto our integrated primary cell atlas (Fig. 4A). The reference mapping relies on the transfer learning capacity with the scArches principle^30^ in both scANCVI and scANVI. The human and mouse neural organoid data were mapped to the respective human and mouse model we described above (scANCVI model for human, scANVI model for mouse), to represent the organoid cells by the same latent representation as the primary cells of the same species. Based on the primary–organoid shared representation, we built a bipartite kNN graph between the query (organoid) cells and the reference (primary) cells, which was then used to transfer the cell cluster labels defined with the primary atlas to the organoid cells. The transferred cell class and regional information were then assigned based on the transferred cell cluster labels. The bipartite kNN graph was also used to generate a UMAP representation for the organoid cells for visualization. The transferred cell class and regional annotation largely agreed with the original HNOCA and MNO annotations (Fig. 4B-C; Supplementary Fig. 7). In total, we got 1,020,810 HNOCA cells from organoids up to three months of age and 38,696 mouse organoid cells, which were mapped to neural clusters (RG, IPC, neuron) of the primary atlas.

**Fig. 4.**
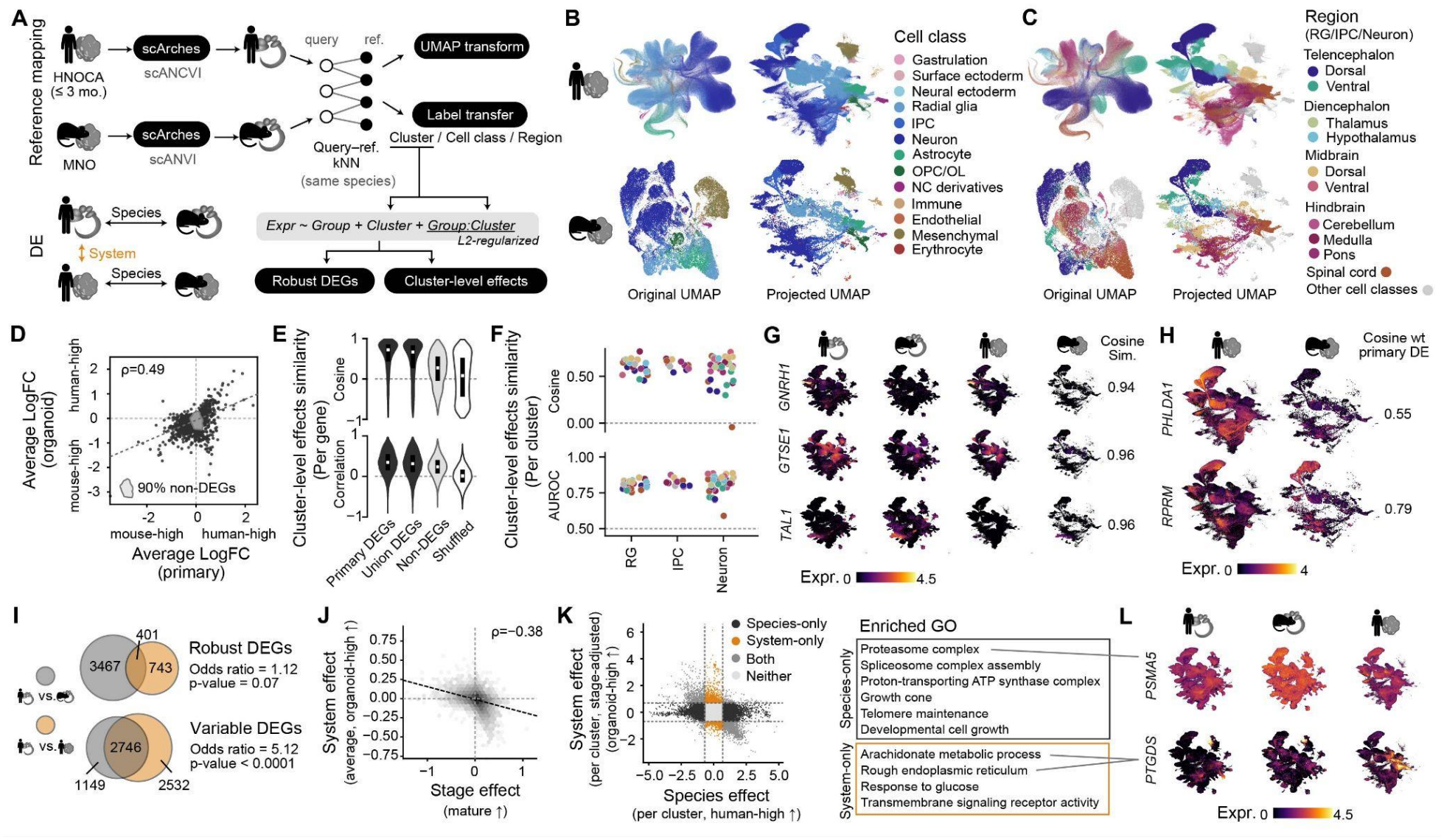
Projection of human and mouse neural organoids shows recapitulation of *in vivo* species differences, and their distinctions from organoid-primary differences. (A) Schematic of the reference mapping and DE analyses. (B-C) UMAP embeddings of the human (top) and mouse (bottom) neural organoid cells, in their original embeddings (left) and projected atlas UMAP embedding (right), colored by transferred cell class (B) and assigned CNS region (C). (D) Average log-transformed fold change between human and mouse in primary tissue (x-axis) and organoids (y-axis) for the union of robust DEGs of both systems (n = 4,566). The gray area marks the region containing 90% of non-DEGs. ρ, Spearman correlation. (E) Distributions of per-gene similarity of cluster-level species effects between primary tissue and organoids, measured by cosine similarity (top) and Pearson correlation (bottom), for robust DEGs of primary tissue, the union of robust DEGs of both systems, non-DEGs, and shuffled controls (permutation across genes). (F) Per-cluster similarity of species effects across species DEGs between primary tissue and organoids, measured by cosine similarity (top) and AUROC (bottom). Each dot is a neural cluster, grouped by cell class and colored by assigned region. (G) UMAP embedding, colored by expression of *GNRH1*, *GTSE1* and *TAL1* in human primary, mouse primary, human organoid and mouse organoid cells (left to right). Numbers show the cosine similarity between cluster-level species effects in primary tissue and organoids. (H) UMAP embedding, colored by expression of *PHLDA1* and *RPRM* in human and mouse organoid cells. Numbers show the cosine similarity with cluster-level species effects in primary tissue. (I) Overlaps between DEGs of the species comparison in primary tissue (gray -human vs. mouse) and of the system comparison (orange -primary vs. organoid in human), for robust (top) and variable (bottom) DEGs. Only genes tested in both comparisons are included. The p-values are based on two-sided Fisher’s exact test. (J) Average system effect (organoid vs. primary in human) against stage effect estimated in primary tissue per gene (n = 11,847). The dashed line shows the linear fit. ρ -Spearman correlation. (K) Scatter plot shows species effect against stage-adjusted system effect for each gene-cluster pair among robust DEGs of either comparison. Dashed lines mark two-fold-change thresholds. Texts show representative GO terms enriched in species-only and system-only DEGs. (L) UMAP embedding, colored by expression of *PSMA5* and *PTGDS* in human primary, mouse primary and human organoid cells (left to right).

With the transferred cluster labels, we applied the same L2-regularized regression-based DE analysis with species-to-dataset variance ratio filtering to compare human and mouse organoid cells, identify species DEGs, and quantify their effect size on cluster-level (Fig. 4A). We identified 1,368 robust DEGs between human and mouse organoid cells (Supplementary Table 2), which showed significant overlap with the robust DEGs in the primary tissues (overlap = 583, odds ratio = 2.05, Fisher’s exact test P<0.0001).

We further quantified the similarities of species effects of those DEGs in the primary and organoid systems. The cross-cluster average species effects for the union of robust DEGs in primary and organoids (*n* = 4,566) were significantly and positively correlated between organoids and primary tissue (Spearman ρ = 0.49; Fig. 4D). Among those species DEGs, 3,598 of them (79%) show consistent direction of their average species differences. We also compared the cluster-level species effects estimated by primary and organoid tissues per DEG with cosine similarity and Pearson correlations. For both the primary DEGs and the union of DEGs from both systems, both similarity metrics are significantly higher than both of the non-DEGs and permutations by genes (Wilcoxon’s rank sum test, P<0.0001; Fig. 4E). In addition, we also looked into each cell cluster, and checked whether the organoid species effects across species DEGs agreed with those in primary tissue by estimating cosine similarities of their estimated species effect per cluster, and median area under the receiver operating characteristic curve (AUROC). Almost all the neural clusters showed high species effect similarities between primary and organoid tissues (Fig. 4F). The only exception was a spinal cord neuron cluster, probably due to the lack of spinal cord representation in the organoid data. Supporting the global characterization, we identified genes whose human-mouse expression differences were almost perfectly recapitulated in organoids, including *GNRH1*, *GTSE1* and *TAL1* (Fig. 4G). Besides, the previously mentioned telencephalon-biased DEGs, *PHLDA1* and *RPRM*, also show quite clear recapitulation in neural organoids (Fig. 4H). Together, these results suggest that human and mouse neural organoids reproduce the human-mouse differences of the primary developing CNS.

On the other hand, it has also been reported that cells in the neural organoids show distinct molecular features from their primary counterpart, especially on programs related to metabolism^21,26^. We wondered whether these differences could confound species comparisons that use organoids as a proxy. Therefore, we performed DE analysis between the human cells in our primary atlas and cells in HNOCA with the same approach as described, on the 12,182 genes detected in at least 1% of either primary or organoid human neural cells (Supplementary Table 2).

Next, we compared the differences between human organoids and primary human tissue (system effect) with the human-mouse differences in primary tissue (species effect). The two effects targeted largely different genes. The 1,155 robust system DEGs (among which 1,144 were tested in both comparisons) did not overlap significantly with robust species DEGs (overlap = 401; odds ratio = 1.12, Fisher’s exact test P = 0.07; Fig. 4I). In contrast, variable DEGs of the two comparisons were strongly overlapped (2,746 shared genes; odds ratio = 5.12, P < 0.0001; Fig. 4I). This suggests that much of the apparent overlap between system and species differences came from genes that are sensitive to experimental context, and the introduced dataset-variance filter removed most of it. Consistent with this, species DEGs did not show a higher system-to-dataset variance ratio than other genes, and system DEGs did not show a higher species-to-dataset variance ratio (Wilcoxon rank-sum test, P = 0.12 and P = 0.10; Supplementary Fig. 8).

We hypothesized that parts of the differences between human primary and organoid tissues could reflect their mismatch on developmental stage and maturation. To test the hypothesis, we compared the average system effect per gene with its stage effect estimated using the primary tissue. The two were negatively correlated (Spearman correlation ρ = −0.38, *n* = 11,847 genes; Fig. 4J). We got a similar correlation when the stage effect was estimated with mouse data alone (ρ = −0.31; Supplementary Fig. 8). It indicates that genes with lower expression in neural organoids tend to increase as development proceeds *in vivo*, and implies a delayed or incomplete maturation of organoid cells.

Finally, we examined species and system effects at the resolution of individual gene-cluster pairs (Fig. 4K), after regressing out the potential contribution of the stage effect from the system effect. Among robust DEGs of either comparison, most gene-cluster pairs with a strong effect (fold change > 2) showed it in only one comparison: 4.1% of the gene-cluster pairs show strong effects specific to the species comparison, 0.4% specific to the system comparison, while 0.7% were shared by both. We identified genes whose strong effects were enriched for one type of difference across clusters, resulting in 430 species-only DEGs, 112 system-only DEGs, and 137 DEGs with shared effects. Focusing on the species-only and system-only DEGs, while the two gene sets commonly target several energy-related functions such as “respiratory chain complex” (Supplementary Fig. 8), they were also linked to distinct functions (Fig. 4K; Supplementary Fig. 8). Species-only genes were enriched for the proteasome complex, spliceosome complex assembly, the proton-transporting ATP synthase complex, the growth cone, telomere maintenance and developmental cell growth. For example, the proteasome subunit *PSMA5* was higher in mouse cells than in human cells in both primary tissue and organoids, and human organoids matched primary human tissue (Fig. 4L). System-only genes were enriched for arachidonate metabolic process, the rough endoplasmic reticulum, response to glucose and transmembrane signalling receptor activity. This agrees with the metabolic and endoplasmic reticulum stress signatures reported for organoids before^21,26^. For example, the prostaglandin D2 synthase *PTGDS* was induced in human organoids relative to both primary human and primary mouse tissue (Fig. 4L).

We further examined whether these genes include risk genes of neurodevelopmental disorders (NDD) identified by human genetic studies (STAR Methods). Species-only, system-only and shared effect DEGs were all enriched for risk genes of developmental delay identified by exome sequencing, but mostly not for risk genes of autism, schizophrenia or epilepsy (Supplementary Fig. 8). There are more NDD risk genes showing strong differences between human and mouse than between human organoids and primary tissue, although the system-only DEGs showed a higher fold enrichment.

These results show where organoids are good proxies for human development. Processes such as proteasome function, growth cone and cell growth programs differ between species but are preserved in organoids, so human organoids are suitable for studying them. Processes linked to lipid signalling, glucose response and endoplasmic reticulum homeostasis are affected by the *in vitro* system, so interpretation of differences on them in organoids needs to be careful, and confirmed in primary tissue or other model organisms.

## Discussion

In this study, we reconstructed an integrated transcriptomic cell atlas of the early developing human and mouse CNS, covering both the brain and spinal cord, from 4 to 12 PCW in humans and from E7 to E18.5 in mice. We aligned the human and mouse developmental time points into four matched stages, and observed overall conservation on both the cell type composition and the overall transcriptomic profiles of the early developing CNS between the two species. It suggests that the relative timing of developmental events is similar in the two species, despite the huge difference on the time scales. Therefore, our results suggest that at the global level, early CNS development in the mouse largely reflects that in humans, although specific programs and regions differ between the two species.

When performing the comparison between the two species on gene expression of the matched cell populations, one key observation is that the overall differences between datasets of the same species were at least as large as differences between species. Interestingly, about half of the genes that were nominally differentially expressed between human and mouse did not show species differences exceeding the variation across datasets of the same species. Different datasets, regardless of whether they represent the same species or not, were mostly generated by different labs with substantial differences in sampling strategies, tissue handling, experimental protocols and sequencing technologies. When one dataset profiles only one species, these differences are confounded with species. However, this confounding has rarely been quantified in cross-species comparisons. For instance, ANTIPODE^19^ tried to mitigate technical effects with uniform data reprocessing and batch effect modeling in the model, but the contribution of dataset differences to the observed species divergence was not quantitatively assessed. In our estimation, this contribution was substantial for many, although not all the genes. The variable DEGs, which show substantial variations among datasets of the same species, were enriched for ribosomal and respiratory chain components and for synapse- and cell projection-related functions. Without the proper quantification on the dataset effect, they could have been interpreted as interesting biological differences between species. It is worth noting that the variable DEGs of the species comparison and those of the human primary-organoid comparison show strong overlaps, suggesting that a common set of context-sensitive genes contributes to apparent differences in both comparisons. We believe that contrasting differences of interest with the variation between datasets of the same condition is a generalizable strategy that can help for comparisons based on independently generated datasets.

The robust differences we identified between human and mouse were enriched in programs that are usually considered housekeeping functions, including the proteasome, mitochondrial components, ribosome biogenesis, spliceosome assembly and telomere maintenance. We hypothesize that this is linked to the previously reported substantial species differences on developmental tempo, the speed at which tissues and biological processes progress through developmental stages^33,34^. For instance, the differentiation program of spinal motor neurons is about twice as fast in mice as in human cells *in vitro*^35^. The segmentation clock oscillates with a period of 2–3 hours in mice and 5–6 hours in humans^36^. These developmental tempo differences across species are reported to be related to differences in protein stability and turnover^35,37^, as well as with mitochondrial and metabolic activity^38,39^. Recently, human neural progenitors have been shown to have lower proteasome abundance and activity than the mouse counterparts, and modulating proteasome activity changed the pace of neuronal differentiation^40^. In agreement with these findings, we observed higher transcript abundance of proteasome subunits such as *PSMA5* in mice than humans in our atlas, as well as mitochondria-related genes among the robust DEGs.

Our analysis also suggests that species differences are not uniformly distributed across the CNS. The dorsal and ventral telencephalon are the most divergent regions between human and mouse. The telencephalon has expanded considerably during primate evolution, and many studies of human-specific features of brain development have focused on the neocortex^2,3,22,23^. Supporting this notion, our results suggest the telencephalon is the most divergent region already at the very early developmental stages. Among the telencephalon-biased differences, the human-high module M7 was enriched for extracellular matrix (ECM) genes, and ECM components produced by human cortical progenitors have been proposed to support their proliferative capacity^41^. Besides, part of the telencephalic divergence may reflect a species difference in developmental timing that is specific to this region. Although the order of neurodevelopmental events is highly conserved in mammals^42^, the timing of corticogenesis in primates has been shown to be later relative to rodents^43^.

Our comparisons with human and mouse neural organoids may also help to inform the choice of model systems for studying human CNS development. Mice and human neural organoids have complementary strengths. The mouse model provides the *in vivo* context and tissue maturity, and our results suggest that it largely reflects human early CNS development at the level of both cell type compositions and gene program activities. Meanwhile, there are also non-negligible molecular differences between the two species. Our observation that neural organoids of the two species reproduced a large part of the species differences observed *in vivo*, implies that these species differences could be more substantial than the differences between *in vivo* and *in vitro* systems. On the other hand, while human neural organoids offer the human genetic context, they introduce technical artifacts, which as our results suggest, target different processes from the differences between human and mouse. They are partly related to maturation and cellular stress^21,26^. In addition, more NDD-associated genes differ between human and mouse than between organoids and primary tissue, while the organoid-specific differences are relatively enriched for such genes. Our atlas and the analysis presented above provide a quantitative reference to assess, for a given region or biological process, how well each system reflects human development *in vivo*.

Our integrated atlas and the associated computational framework are also intended as a resource for the community. With the transfer learning capacity of the models we used, new *in vivo* or *in vitro* datasets of either species can be projected onto the atlas, which allows projection-based annotations on cell class and CNS region, as well as comparisons with the existing data or with other projected data. Several components of our framework can be useful in other applications. The fabricated batch label approach can reduce over-integration when batches coincide with regions or other biological covariates. scANCVI is designed to preserve the local structure within each sample during integration. The MKNN approach does not require a single shared embedding for all cells, but combines a representation per species with a dedicated cross-species embedding, and could be extended to more species or systems.

In summary, our study provides a quantitative comparison of early human and mouse CNS development that takes differences between datasets into account, and a reference for evaluating *in vivo* and *in vitro* models of human CNS development. In the future, extending the atlas to non-human primates, later developmental stages, and multi-omic measurements will further refine this comparison.

### Limitations of the study

We acknowledge several limitations of the study. First of all, our integrated atlas is built entirely from published datasets with different sampling and experimental procedures. Our mitigation to contrast species and dataset variation cannot fully address the technical factors, and at the same time may also introduce false negatives. Second, the human data we retrieved cover only 4-12 PCW and thus have missed the counterpart of mouse gastrulation and likely also the latest time points. Also, our cross-species comparison was restricted to only one-to-one orthologues in human and mouse, and therefore did not cover human-specific genes such as *NOTCH2NL*^44^ and *ARHGAP11B*^45^. The mouse neural organoid data came from one single study with a limited number of cells and sampled at relatively late time points, which could have reached a more mature state than all the other datasets, confounding the comparison. The neural organoid data of both species also have relatively poor coverage on the spinal cord. Lastly, all the data we retrieved, curated and analyzed were transcriptomic data. Other data modalities including proteomics and metabolomics would help to verify many of the metabolism-related differences we observed.

## Resource Availability

### Lead contact

Requests for further information and resources should be directed to and will be fulfilled by the lead contact, Zhisong He.

### Materials availability

This study did not generate new unique reagents.

### Data and code availability

- This paper analyzes existing, publicly available data. The accession numbers of the datasets are listed in the Key Resources Table.
- The mouse neural organoid data were shared by the authors of the original study^29^.
- The integrated human-mouse atlas, the human and mouse atlases, and the trained models for projecting new data are deposited at Zenodo (https://doi.org/10.5281/zenodo.25135924). All original code is available on GitHub (https://github.com/quadbio/human_mouse_dev_cns_atlas/).
- Any additional information required to reanalyze the data reported in this paper is available from the lead contact upon request.

## Acknowledgments

We thank all members of the Treutlein lab for discussions and feedback. We thank J. Gray Camp and Jean-Samuel Dupré for access to the mouse neural organoid data. We thank J. Gray Camp, Jean-Samuel Dupre, Marina Signer and Qianhui Yu for fruitful discussions. We thank Marius Lange and Hannah Winter for support in CellMapper and DiagVI. The work was funded by the Swiss National Science Foundation (Project Grant CR00-5-239860, Z.H.).

## Author contributions

Z.H. conceived the project, with input from B.T.. Z.H., S.L., and I.M.E. collected and curated the data. Z.H. designed and implemented fabricated batch label, scANCVI and mosaic kNN approaches. Z.H., S.L. and I.M.E. performed QC, cell type label harmonization, data integration and benchmark. Z.H. performed cross-species comparison. Z.H. performed data projection of the neural organoid data and primary-organoid comparison. Z.H. wrote the manuscript with input from all the authors. All authors read and approved the final manuscript.

## Declaration of generative AI and AI-assisted technologies in the manuscript preparation process

During the preparation of this work, the authors used Claude Code (Opus 5.5) in order to assist summarizing previous relevant publications, writing code for styling some of final figures, providing suggestions on text edit, and reviewing the codes and manuscript for errata. After using this tool and service, the authors have reviewed and edited the content as needed, and take full responsibility for the content of the published article.

## STAR Methods

### Key resources table

| **Deposited data** |  |  |
|---|---|---|
| DS-H1 (cerebellum) | Aldinger et al.<sup>5</sup> | https://explore.data.humancellatlas.org/projects/85a9263b-0887-48ed-ab1a-ddfa773727b6 |
| DS-H2 (multi-region) | Bhaduri et al.<sup>6</sup> | https://assets.nemoarchive.org/dat-9jd8xw6 |
| DS-H3 (multi-region) | Braun et al.<sup>7</sup> | https://cellxgene.cziscience.com/collections/4d8fed08-2d6d-4692-b5ea-464f1d072077 |
| DS-H4 (multi-region) | Eze et al.<sup>8</sup> | https://assets.nemoarchive.org/dat-0rsydy7 |
| DS-H5 (thalamus) | Kim et al.<sup>9</sup> | http://cells.ucsc.edu/?ds=dev-thal |
| DS-H6 (spinal cord) | Li et al.<sup>10</sup> | GEO: GSE219122 |
| DS-H7 (spinal cord) | Rayon et al.<sup>4</sup> | GEO: GSE171892 |
| DS-H8 (spinal cord) | Zhang et al.<sup>11</sup> | GEO: GSE136719 |
| DS-H9 (cerebellum) | Zhong et al.<sup>12</sup> | GEO: GSE165657 |
| DS-M1 (spinal cord) | Delile et al.<sup>16</sup> | ArrayExpress: E-MTAB-7320 |
| DS-M2 (thalamus) | Govek et al.<sup>15</sup> | https://cellxgene.cziscience.com/collections/d5cad3f0-56b6-4fbe-8f2b-be92a8c7820f |
| DS-M3 (multi-region) | La Manno et al.<sup>13</sup> | SRA: PRJNA637987 |
| DS-M4 (cerebellum) | Sepp et al.<sup>14</sup> | https://cellxgene.cziscience.com/collections/72d37bc9-76cc-442d-9131-da0e273862db |
| HNOCA | He et al.<sup>21</sup> | https://doi.org/10.5281/zenodo.11203684 |
| Mouse neural organoid atlas | Dupré et al.<sup>29</sup> | Shared by the authors |
| Integrated atlas and models | This paper | https://doi.org/10.5281/zenodo.25135924 |
| **Software and algorithms** |  |  |
| Scanpy | Wolf et al.<sup>46</sup> | https://scanpy.scverse.org/en/stable/ |
| scVI | Lopez et al.<sup>31</sup> | https://scvi-tools.org/ |
| scANVI | Xu et al.<sup>27</sup> | https://scvi-tools.org/ |
| scANCVI | This paper | https://github.com/zhisonghe/scancvi |
| ANTIPODE | Schmitz et al.<sup>19</sup> | https://github.com/mtvector/scantipode |
| DiagVI | Winter et al. | https://scvi-tools.org/ |
| snapseed | He et al.<sup>21</sup> | https://github.com/devsystemslab/snapseed |
| CellMapper | Marius Lange | https://github.com/quadbio/cellmapper |
| pysimspec | He et al.<sup>47</sup> | https://github.com/quadbio/pysimspec |
| umap_transfer | This paper | https://github.com/zhisonghe/umap_transfer |
| fenrir | This paper | https://github.com/zhisonghe/fenrir |
| scib-metrics | Luecken et al.<sup>32</sup> | https://github.com/YosefLab/scib-metrics |
| DE and variance decomposition | This paper | https://github.com/zhisonghe/util_single_cell_public |
| Reproduction code | This paper | https://github.com/quadbio/human_mouse_dev_cns_atlas |

### Experimental model and study participant details

This study only used previously published, de-identified single-cell RNA-seq data. Ethical approval and informed consent were obtained by the original studies, as described in the corresponding publications. The human data cover 4-12 PCW and the mouse data cover E7-E18.5. Supplementary Table 1 lists the datasets, individuals, profiled regions, developmental ages, and experimental platforms.

### Method details

#### Data retrieval and curation

Published scRNA-seq data of the developing human and mouse CNS were collected (Supplementary Table 1). For each dataset, the count matrices and cell metadata of the cells retained by the original study were retrieved. The metadata were harmonized across datasets, to collect information including sample, individual, developmental age (PCW for human and embryonic day for mouse), targeting region and experimental platform. Technical covariates such as dissociation, cells/nuclei aren’t consistently available in the original metadata, so they were collected but not included in the following analysis in this study and were hypothesized to be partly captured by the dataset information. For human datasets, genes detected in only one dataset were excluded, and the data were restricted to samples of the first trimester (≤12 PCW). For mouse datasets, the data were restricted to samples ≤ E18.5.

Quality control was then applied to each sample separately. Firstly, cells with ≤500 detected genes were discarded, and samples with ≤100 cells were removed. For the remaining samples, if numbers of detected genes (nGenes) per cell showed a bimodal distribution, cells below the valley between the two modes, estimated by kernel density estimation, were removed^21^. Next, cells were discarded as outliers if their z-scaled log-transformed nGenes fell outside of the 2.5th–97.5th percentiles, or z-scaled log-transformed mitochondrial transcript fraction is beyond the 97.5th percentile of the standard normal distribution.

#### Reference-based cell type label curation and harmonization

To obtain consistent cell type labels for the label-aware integration approaches, different cell type labels were transferred from one reference dataset to the other datasets of the same species.

For the human datasets, the Braun et al. dataset^7^ was chosen as the reference for its broadest regional coverage. Its cell class annotations were firstly summarized into the following categories: NPC, Neuron, Glia, Oligo, Neural crest, Placodes, Immune, Mesenchymal, Endothelial, Erythrocyte. Since its regional annotation is fully based on the dissected tissue labels, many cells were only annotated at a coarse level, and may be mislabeled due to mis-dissection, the regional labels were next refined at the single-cell level. In brief, each cell was represented by reference similarity spectrum (RSS)^22^ to the average expression profiles of the 617 author-defined clusters across the highly variable genes of the original study with Python reimplementation in the *pysimspec* package (https://github.com/quadbio/pysimspec). Next, a weighted k-nearest neighbor (kNN, k=50) graph was built based on the RSS space. Each edge was weighted by the squared Jaccard index^21^. For each cell, a score of each dissection-based regional label was calculated as the sum of edge weights to its neighbors with the label. The scores were then summed along the regional hierarchy, and each cell was assigned by descending the hierarchy from the root and choosing the branch with the highest score at each level. This procedure assigns one of nine regions (dorsal/ventral telencephalon, thalamus, hypothalamus, dorsal/ventral midbrain, cerebellum, pons, medulla) or head to every cell. To transfer the information to other datasets, an scVI^31^ model was firstly trained given the Braun et al. dataset (individual as batch), which was then used to train a label-aware semi-supervised scANVI model^27^. Cells of the neural classes (NPC, Neuron and Glia) were labeled by the combination of their cell class and refined region, while cell class labels were used directly by the other cells. Labels with ≤100 cells were set as unknown. Next, other datasets were projected to this model following the scArches strategy^30^, and the labels were transferred with the *CellMapper* package (https://github.com/quadbio/cellmapper) based on the weighted kNN defined by the ‘hnoca’ kernel^21^. For the spinal cord datasets, while the cell class labels were transferred the same way, the regional labels of their neural cells were directly set as spinal cord.

For the mouse datasets, the La Manno et al. dataset^13^ was used as the reference. Similar to the procedure applied to the human reference dataset, an scVI model was firstly trained, followed by fine-tuning with the author-provided cell type labels using scANVI. Other mouse datasets were then projected to the reference as mentioned above, with the cell type labels transferred with *CellMapper*. For the cells in the spinal cord dataset, a prefix of “Spinal cord” was added to the transferred cell type labels.

It is worth noting that the labels obtained with the above procedure were only used to train the integration models. To obtain labels that are independent of any integration for benchmarking, all cells were additionally annotated with snapseed^21^ using a cell type hierarchy with attached marker genes (Supplementary Data 1). The annotation was applied to Leiden clusters calculated on the principal component analysis (PCA) of each species without integration, and the fine-level labels (level 5) were used to evaluate integration.

#### Fabricated batch labels

To prevent batch correction from removing regional differences, the fabricated batch labels were introduced. First, for each species, individuals were grouped by developmental age into three bins, each with four weeks for human samples and four days for mouse samples. Next, the profiled regions of each individual were summarized into region groups. For the human datasets, the region groups include telencephalon, diencephalon, midbrain, hindbrain and spinal cord. Samples profiling the whole head or brain were considered to cover all four brain groups, and samples profiling forebrain were considered to cover both telencephalon and diencephalon. For mouse datasets, the region groups include embryo, forebrain, midbrain, hindbrain and spinal cord, and similarly, samples profiling the whole head were considered to cover forebrain, midbrain and hindbrain.

Next, the fabricated batch label reconstruction procedure curated a list of pairable individuals, if two individuals were in the same age bin with non-overlapping region groups. From the curated pairable individual list, pairs were formed iteratively. In each iteration, the individual with the fewest pairable partners was paired with the pairable partner that itself had the fewest pairable partners. Once the pair was formed, both individuals were removed from the pool. The iteration stopped when no more than two individuals with more than one pairable partner remained. For each pair, the randomly selected two-thirds of cells of each individual would keep the original individual label, while a new batch label was assigned to the remaining one-third of the cells from both individuals. Individuals without a partner kept all their cells under their own label.

#### Human and mouse data integration per species

For each species, the data were integrated with scVI^31^, scANVI^27^ and scANCVI (https://github.com/zhisonghe/scancvi), with either individuals or fabricated batches as the batch variable. scANCVI extends scANVI with a graph Laplacian loss, which encourages cells that are neighbors within a batch to remain close in the integrated latent space. In this study, the cell neighbors were defined per fabricated batch with the following procedure: highly variable genes (HVGs, n = 3,000) were identified using the Seurat v3 flavor, followed by principal component analysis to estimate the top-30 principal components (PCs). A k-nearest neighbor (kNN) graph (k=15) was built with the PC space, and a diffusion map with 30 components was then calculated given the kNN graph. With the resulting diffusion component space, another kNN graph (k=15) was then reconstructed as the input to scANCVI. The edges in the graph were weighted by their connectivities (denoted as *w_ij_* for cells *i* and *j*). During the training of scANCVI, the graph Laplacian loss was calculated for each minibatch:

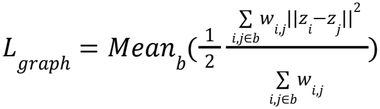

Here, *z_i_* represents the latent representation of cell *i*. The total loss was defined as:

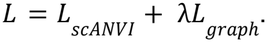

In this study, all models were trained on the raw counts of HVGs, with 2,715 genes for human datasets and 4,647 genes for mouse datasets. All models were constructed with 20 latent dimensions, two hidden layers of 512 units, layer normalization, a dropout rate of 0.2 and covariate encoding, and trained with a batch size of 1,024. The reference-based labels described above were used as cell type labels for scANVI and scANCVI. Both scANVI and scANCVI were initialized with the trained scVI model. For scANCVI, λ was set to 10 in this study.

#### Benchmark of within-species integration

Six embeddings, including PCA, scVI / scANVI with individuals as batches, and scVI / scANVI / scANCVI with fabricated batches as batches, were benchmarked using scib-metrics^32^. The benchmark was done by taking individuals as the batch labels, and the snapseed level-5 labels as the cell type labels. Cells without a snapseed level-5 label were excluded from the benchmark. The bio-conservation metrics included isolated labels, KMeans NMI and ARI, silhouette label and cLISI. The batch-correction metrics included BRAS, iLISI, kBET and graph connectivity. Each metric was min-max normalized across the six methods, and the total score was calculated with the scib-metric default (0.4 × batch correction + 0.6 × bio-conservation). For the human datasets, the benchmark was performed on five random subsets of approximately 585,000 cells each, and the scores were averaged across subsets. Every cell in the human datasets was guaranteed to be included in at least one subset.

#### Cross-species joint embedding and benchmark

Human-mouse one-to-one orthologous genes were retrieved from Ensembl BioMart (Ensembl release 115), of which 15,553 genes were present in both atlases. Both atlases were restricted to these genes with symbols harmonized to the human version. Cross-species embeddings were constructed by reciprocal projection. In brief, for each species, scANVI and scANCVI models with fabricated batches were firstly retrained given the selected genes, either the intersection (1,666 genes) or the union (4,138 genes) of the HVGs per species. It is worth noting that all the models were trained based on the re-trained scVI model with the corresponding gene input. The cells of the other species were then projected to each model with the scArches strategy. For each cell, the latent representations of the human and the mouse models were concatenated, resulting in a 40-dimensional joint embedding. This procedure resulted in four different embeddings. These embeddings were compared with PCA, ANTIPODE^19^ and DiagVI (https://docs.scvi-tools.org/en/1.5.0/user_guide/models/diagvi.html). For PCA and ANTIPODE, the union HVGs with human-mouse one-to-one orthologs were used to train the models. For DiagVI, HVGs per species coupled with the feature graph as the human-mouse orthologous relationship were provided for training. Two DiagVI models were trained, one with the same cell type labels used in scANVI and scANCVI provided, while the other one without. In total, eight different human-mouse joint embeddings were obtained.

The benchmark of these joint embeddings focused on whether cells of the same cell type in the two species are linked in the bipartite kNN graph reconstructed with those embeddings. In brief, for each embedding, the snapseed level-5 labels were transferred from one species to the other with *CellMapper* (k = 30, ‘hnoca’ kernel). Cells without a snapseed level-5 label were excluded from the benchmark. Only labels shared by both species were considered. For each of the human-to-mouse and mouse-to-human label transfer, two metrics were then calculated. The Pearson correlation between the transferred probability and the one-hot encoded snapseed label across query cells was calculated per label and averaged across labels. The mean squared difference between the transferred probabilities and the one-hot encoded label was calculated per query cell, averaged across cells and subtracted from one (inverted distance). It resulted in four metrics, which were min-max scaled across embeddings for each of them, and then averaged into a total score.

#### Mosaic kNN graph for cross-species integration

To combine the species-specific atlases with the cross-species embedding, a mosaic kNN (MKNN) graph was constructed. In brief, for each cell, 50 nearest neighbors among cells of the same species were identified in the selected species-specific embedding (scANCVI with fabricated batches for human datasets, scANVI with fabricated batches for mouse datasets). Meanwhile, 50 nearest neighbors among cells of the other species were identified based on the selected human-mouse joint embedding (reciprocal projection of scANVI with intersection HVGs with human-mouse one-to-one orthologs). To make distances of the three kNN graphs comparable, the distances of each kNN graph were normalized to the median distance of each cell to its middle (26th of 50) neighbor. The three graphs were then merged, so that each cell had 100 neighbors, 50 from each species, and the edge weights were calculated from the merged normalized distances with the UMAP fuzzy simplicial set, as implemented in the *scanpy*^46^ package. In order to perform analysis requiring numeric representations (e.g. cell cluster dendrogram with scanpy.tl.dendrogram()), an UMAP representation with 50 dimensions was also calculated as the proxy, given the resulting MKNN graph as the input neighbor graph.

#### Cross-species joint clustering of cells and cell type annotation

The MKNN graph was used to generate the UMAP embedding for visualization and Leiden clustering (resolution = 5) with *scanpy*. The clustering resulted in 112 clusters. The clusters were manually annotated into 13 cell classes, based on canonical marker genes and the distribution of the reference-based class labels.

To assign CNS regions to the clusters, an enrichment ratio (observed / expected number of human cells) was calculated for each reference-based regional label in each cluster of radial glia (RG), IPCs, neurons and astrocytes, based on the human cell numbers per cluster per annotated regions and contrast to the overall proportion across all human neural cells. The cluster, including its mouse cells, was assigned to the region with the highest enrichment ratio. If the enrichment ratio of the second-ranked region was less than 2 below that of the enrichment ratio of the first-ranked region, the second-ranked region was recorded as a secondary region of the cluster.

#### Developmental stage alignment

Sample time points were firstly rounded (PCW for human, embryonic day for mouse) into bins. Adjacent rounded time points were merged in case there were too few cells or too biased dataset composition (human 10 and 11 PCW, mouse E12 and E13, mouse E17 and E18/E18.5). For each time bin, the cluster composition was calculated, and pairwise cosine similarity of the compositions was calculated between every time bin of the two species.

To account for dataset effects, a multinomial logistic regression was additionally fitted to the cluster composition of each individual with the dataset as the covariate. Here, a pseudocount of 0.5 was added to every cluster in every dataset. With the fitted model, the Pearson residuals were calculated. The residuals were averaged per time point and compared between species in the same way. For the per-region analysis, the cluster composition of each time point was calculated separately for each region and compared between species by cosine similarities without dataset correction. Individuals with 200 or fewer cells in a region were excluded from the analysis of that region. Based on the alignment, the time points were grouped into four matched stages: S1 (mouse E7), S2 (mouse E8-10; human 4-5 PCW), S3 (mouse E11-14; human 6-8 PCW) and S4 (mouse E15-18; human 9-12 PCW).

#### Species enrichment of cell clusters

To test species enrichment for each cluster, datasets per species which were depleted in each cluster were firstly identified and excluded. Here, a dataset was considered as depleted if its proportion among the cells of that species in the cluster was more than 1.2-fold lower than its proportion among all cells of that species (pseudocount = 1). With the remaining datasets, the odds ratio (OR) of the cluster being human versus mouse was then calculated as:

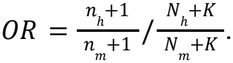

Here, *n_h_* and *n_m_* are the numbers of human and mouse cells in the cluster, *N_h_* and *N_m_* are the total numbers of human and mouse cells in the remaining datasets, and K = 112 is the number of clusters. Clusters with |log_2_OR| > 3 were considered as enrichment candidates. Next, the OR was recalculated by leaving out one remaining dataset of either species per round. A candidate was considered as species-enriched only if |log_2_OR| > 1 with the same sign in all leave-one-out rounds. Clusters with cells from only one dataset of one species were considered as showing no confident species enrichment.

#### Transcriptomic similarity of matched clusters

The 99 clusters represented in both species and not considered as candidates in the species enrichment analysis were considered in this analysis. For each cluster, the expression of human and mouse cells was averaged separately, and the Spearman correlation between the two profiles was calculated across the intersection HVGs (n = 1,666). To obtain a null distribution, the mouse cluster labels were randomly shuffled 100 times (permutations), and the Spearman correlation between the human profile and the randomly matched mouse cluster profile was calculated for each cluster per permutation. For each cluster, the observed correlation was compared with the mean correlation across permutations with the Wilcoxon signed rank test.

For comparison with the variation between human datasets, the 70 clusters with more than 1,000 cells in at least two human datasets were used. For each of them, the median pairwise Spearman correlation between human datasets was calculated and compared with the human-mouse correlation of the same cluster calculated above.

#### Variance decomposition of gene expression

For each gene with one-to-one human-mouse ortholog and detected in more than 1% of cells of either human or mouse (*n*=12,395 genes), linear models were fitted to its expression across all cells, with cell cluster, stage, species and dataset added sequentially in the mentioned order. The variance explained by each term was defined as the decrease of the residual sum of squares when the term was added. Since the species term was added before the dataset term, the dataset term effectively represented the variation between datasets of the same species, and the sum of the species and dataset terms represented the total variation between datasets.

#### Differential expression between human and mouse

Differential expression (DE) analysis was applied to neural cells (RG, IPCs and neurons; *n*=2,337,066 cells) for the 12,158 orthologous genes with one-to-one orthologs and detected in more than 1% of neural cells of either human or mouse. For each of the tested genes, a linear model was fitted to its log-normalized expression, with cell cluster, stage, species and the species-by-cluster interactions as independent variables. An L2 regularization was applied to the interaction terms only, with a single penalty strength for all genes selected by generalized cross-validation over a log-spaced grid (λ = 0.24). The species effect in a given cluster was defined as the sum of the species main effect coefficient and the interaction coefficient of the cluster, with the species main effect corresponding to the species effect in the reference cluster (cluster 0). The codes to perform the described DE analysis are available at GitHub (https://github.com/zhisonghe/util_single_cell_public).

The resulting full model was then compared to a reduced model with cluster and stage only. The ratio between the residual sums of squares of the reduced and the full models, each normalized by its degrees of freedom, was calculated and converted to a P value with the F-distribution. Bonferroni correction was applied, and genes with adjusted P < 0.01 were considered as nominal DEGs between human and mouse.

Next, for each tested gene, a third model (dataset model) was fitted, where species and its interactions with the cell cluster in the full model were replaced by dataset and its interactions with the cell cluster. Similar to the full model, the interactions of dataset and cell clusters were L2 regularized (λ = 9.46). For each gene, the species-to-dataset variance ratio was defined as the ratio between the decrease of residual sum of squares from the reduced to the full model, and the decrease of residual sum of squares from the reduced model to the dataset model. Nominal DEGs with the species-to-dataset ratio above 0.5 were considered as robust DEGs, and the remaining DEGs as variable DEGs.

#### Identification of DEG modules and functional enrichment

To group robust DEGs into modules, the cell-level human-mouse species differences on the robust DEGs were firstly estimated. In brief, the expression profile of each mouse cell was firstly denoised with *CellMapper* using random walk diffusion on the mouse weighted kNN graph (kernel=’hnoca’) based on the selected embedding for mouse cells (scANVI with fabricated batches). Next, the matched human expression profile of each mouse cell was imputed with *CellMapper* in the similar way, based on the weighted kNN graph (k=50) on selected cross-species embedding (reciprocal scANVI projection with intersection HVGs). The difference between the imputed and denoised profiles was considered as the cell-level human-mouse species differences. These imputation-based human-mouse differences were averaged per cell cluster and compared with the cluster-level species effects of the linear model (species coefficient plus species-by-cluster interaction) using Pearson correlation and cosine similarity, for each robust DEG across clusters, with random gene pairing as the control. In addition, the Pearson correlation between the denoised and imputed profiles across the robust DEGs per cell was calculated as the cell-level transcriptomic similarity between human and mouse. To exclude the possibility that the cell-level similarity was driven by dataset differences, the same procedure was repeated using only DS-H3 and DS-M3, the largest whole-brain dataset per species.

Next, the standard single-cell analysis pipeline with *scanpy* was applied to estimated cell-level human-mouse species differences with genes as observations and cells as features, including data scaling (without centering), PCA (n_comps=20), kNN graph construction (k=20) and Leiden clustering (resolution=1), resulting in 12 modules.

To perform functional enrichment analysis to the robust DEGs, variable DEGs, non-DEGs and each of the robust DEG modules, the Python package *fenrir* was used to perform one-sided hypergeometric test with Benjamini-Hochberg (BH) correction, targeting gene sets in GO biological process, cellular components, molecular functions, Reactome and KEGG which have size between 10 and 500 genes (GO release 2026-07-26, go-basic ontology; MSigDB 2025.1 for Reactome and KEGG). All tested genes were used as the background. All terms with adjusted P<0.05 were considered as significantly enriched terms, except for the comparison of robust DEGs, variable DEGs and non-DEGs, where a threshold of 0.1 was used.

For visualization, representative terms were selected among the enriched terms. In brief, a neighborhood graph of the enriched terms was established, weighted by the shared annotated genes. Louvain clustering was applied to get enriched term clusters. The enriched term with the lowest p-value per enriched term cluster was considered as one representative term.

#### Projection of neural organoid data

Human neural organoid data were obtained from HNOCA^21^ (n=1,770,578 cells). Mouse neural organoid (MNO) data were obtained from the mouse neural organoid atlas^29^ with retinal organoids excluded, with 54,598 cells remaining.

The HNOCA data was projected to the human reference atlas with the human scANCVI model with the scArches strategy^30^ (epochs=30). Similarly, the MNO data was projected to the mouse reference atlas with the mouse scANVI model (epochs=100), both without weight decay. For each query cell, based on the projected latent space, the cell cluster label was transferred from the reference with *CellMapper* (k = 30, ‘hnoca’ kernel). The cell class and region annotation was assigned according to the transferred cell cluster label. For visualization, the query cells were firstly placed on the atlas UMAP embedding as the kNN-weighted average of the UMAP coordinates of their reference neighbors using *CellMapper*, followed by the refinement with *umap_transfer* (https://github.com/zhisonghe/umap_transfer) by stochastic gradient descent. This is similar to the umap_transform() method in the *umap* package, but requires only the reference-query bipartite nearest neighbor graph and UMAP coordinates of the reference cells, and the initialized coordinates of the query cells.

#### Differential expression involving neural organoids

The DE analysis between human and mouse neural organoid cells was done similarly as described above to compare the primary human and mouse CNS cells, with two adaptations: the transferred cell cluster labels were used, and no stage label was introduced as covariates. HNOCA cells were further restricted to neural cells from organoids up to 12 weeks of age (n=1,020,810 cells). Similarly, the DE analysis was performed on genes detected in more than 1% of neural cells in either human or mouse neural organoid atlases (*n*=12,631 genes), and only neural cells in the neural organoids based on the transferred cell class labels were considered. The dataset model and the species-to-dataset variance ratio were reconstructed and calculated as described above, and the same species-to-dataset variance ratio of 0.5 was used to group nominal DEGs into robust and variable DEGs. The DE analysis between human neural organoids and our integrated human primary atlas to quantify the system effect was done in a similar manner, to the 12,182 genes which were detected in more than 1% of neural cells of either human neural organoids or the primary atlases. When extracting and comparing per-cluster effects from the linear model, only cell clusters with at least 50 cells in both groups were considered. As described above, the species or system effect in a given cluster was defined as the sum of the species or system main effect coefficient and the interaction coefficient of the cluster, with the species or system main effect corresponding to the species or system effect in the reference cluster (cluster 0).

The comparison of the human-mouse DE profiles in primary tissue and organoids per cluster was based on the robust DEGs found in the primary human-mouse comparison which were also tested in the human-mouse comparison in neural organoids. In brief, the human-mouse DE profile per cluster in primary tissue and organoids were firstly represented as the estimated species effect across the robust DEGs. Next, the cosine similarity between the two DE profiles was calculated. In addition, in each cell cluster, the robust DEGs were split into mouse-high and human-high groups based on their species effect in the primary atlas in the cluster, and the area under the receiver operating characteristic curve (AUROC) was calculated to quantify how well the species effect estimated with the neural organoid data of the same cluster separated the two groups. The AUROC was not calculated if either human-high or mouse-high robust DEGs of the cell cluster contained fewer than 10 genes.

#### Stage effect and its relation to the system effect

For each gene, the global system effect was defined as its expression differences between human neural organoid and the human primary atlas, averaged across the shared clusters. Stage effects were estimated in two ways. One was the stage coefficients (S2, S3 or S4 versus S1) of the primary human-mouse DE model. Alternatively, for each gene, a linear model was fitted to the log-normalized expression of mouse primary neural cells, with stage and cluster as independent variables. The stage coefficients (S2, S3 or S4 versus S1) were extracted as the estimates. For each option, the stage contrast whose coefficient showed the strongest Spearman correlation with the global system effect across the 11,847 genes tested in both analyses was chosen, resulting in S4-to-S1 contrast for the human-mouse model (ρ = −0.38; S2: −0.06, S3: −0.34) and S3-to-S1 contrast for the mouse-only model (ρ = −0.31; S2: −0.20, S4: −0.28).

#### Comparison of species and system effect

To compare the species (human-mouse differences on the integrated primary atlas) and system (differences between the integrated human atlas and HNOCA) effect, the stage effect was firstly regressed out from the system effect so that both effects could be uncorrelated with the stage effect. To do that, for each cell cluster, linear regression models were fitted for system effects of the 11,847 genes tested in both comparisons with the coefficients of all the three stage contrasts of the mouse-only models as independent variables. The parts of the expression differences explained by the stage coefficients were subtracted from the original system effects of the cell cluster. Next, gene-cluster pairs of the union of robust species and system DEGs were classified into four groups, based on whether their absolute effects exceed ln(2) (i.e. fold change > 2) in the species comparison only, in the system comparison only, in both, or in neither. To summarize the gene-cluster pair classification to the gene level, one-sided binomial test was applied to each gene to see whether its cluster effects were enriched in the ‘species only’, ‘system only’ or ‘both’ group, compared with the overall frequency of the group across all pairs. BH correction was applied to adjust the p-values. DEGs with significant enrichment (BH-corrected p<0.05) in ‘species only’ effects were considered as DEGs with species-only effect, those with significant enrichment in ‘system only’ effects were considered as DEGs with system-only effect, and those with significant enrichment in ‘both’ effects were considered as DEGs with effect on both systems. This resulted in 430, 112 and 137 DEGs with species-only, system-only effects and effects on both systems, respectively.

#### Curation of neurodevelopmental disorder risk gene lists

The neurodevelopmental disorder risk genes were collected from different large-scale genetic association studies and expert-curated gene-disease databases. To avoid circularity with transcriptome-based gene sets, only gene lists supported by human genetic evidence were considered. The gene sets include autism spectrum disorder (ASD), developmental delay (DD) and combined neurodevelopmental disorder (NDD) risk genes from Fu et al.^48^, ASD risk genes from Satterstrom et al.^49^ and Zhou et al.^50^, NDD risk genes from Wang et al.^51^, DD risk genes from Kaplanis et al.^52^, schizophrenia risk genes from Singh et al.^53^, and epilepsy risk genes from the Epi25 Collaborative^54^. The gene-disease databases include the developmental disorder panel of Gene2Phenotype (DDG2P)^55^ (only with confidence “definitive” or “strong”), SysNDD^56^ (only in category “Definitive” with NDD phenotype), the intellectual disability panel of PanelApp^57^, and SFARI Gene^58^ (gene score 1, and syndromic genes). Genes were harmonized to the current HGNC approved symbols, resulting in 9,087 entries with 2,940 unique genes in 19 gene lists (Supplementary Table 3).

Enrichment of the DEG sets with species-only, system-only effects and effects on both systems for the NDD risk gene lists was tested with the EASE score^59^, with the genes tested in both comparisons as the background. P values were adjusted with Bonferroni correction across all tests, and adjusted P < 0.01 was considered significant.

### Quantification and statistical analysis

All the analyses were performed in Python (v3.12.13) with the packages listed in the key resources table. Statistical tests were performed with SciPy (v1.17.1), and the DE and variance decomposition models were implemented with custom code available on GitHub (https:// github.com/zhisonghe/util_single_cell_public). The statistical tests, the exact values of *n* and what *n* represents are reported in the Results section and the figure legends. The detailed procedures are described in the Method details section.

No statistical method was used to predetermine sample size. Randomization and blinding are not applicable to this study. Random subsampling for the human integration benchmark and permutations for the null distributions were performed with fixed random seeds for reproducibility. Non-parametric tests were used where normality could not be assumed. In all box plots, the center line indicates the median, the box ranges show the upper and lower quartiles, and the whiskers extend to 1.5× the interquartile range; outliers are not shown.

## Supplementary Figures

**Supplementary Fig. 1.**
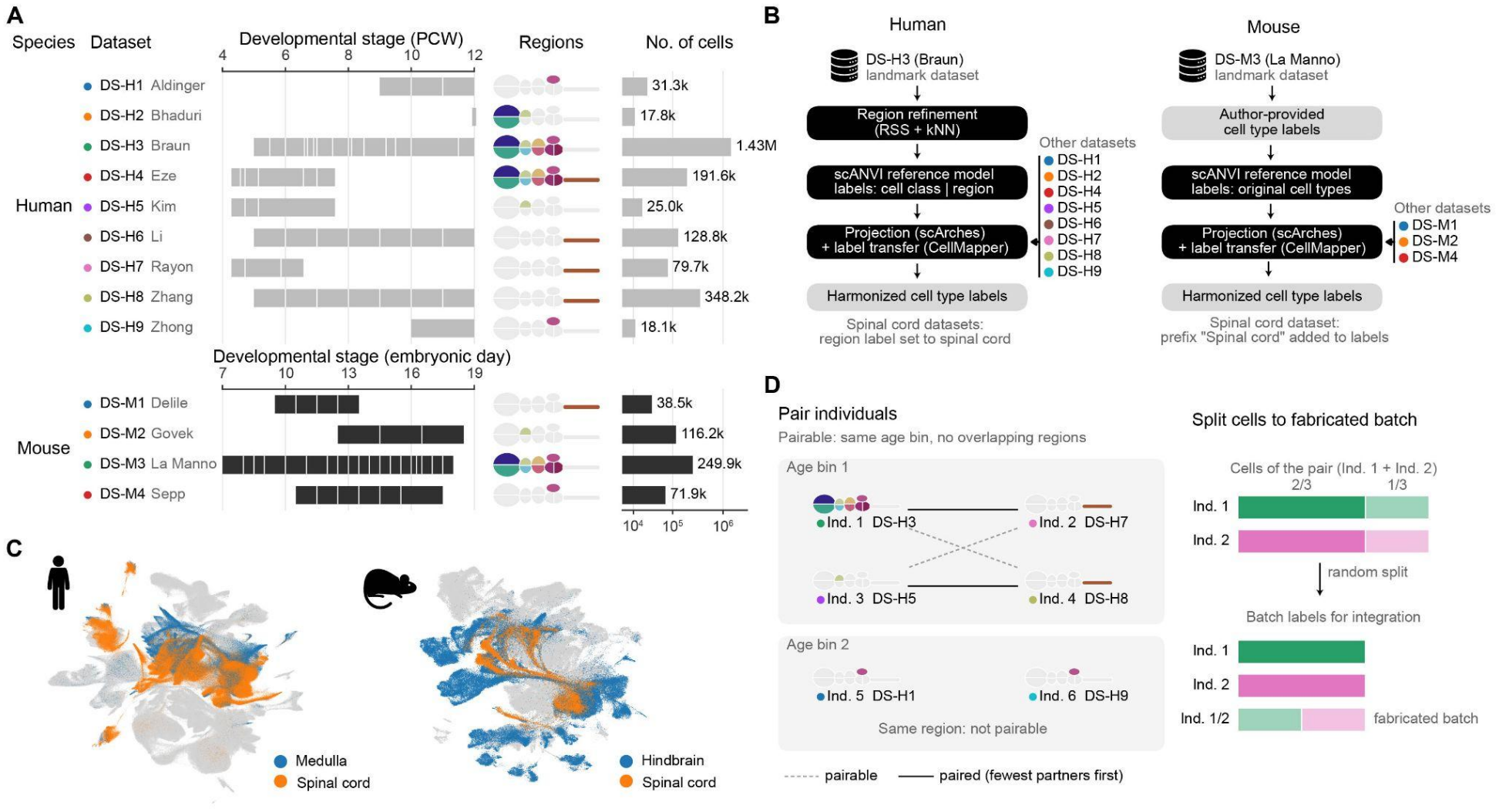
Dataset curation, label harmonization and fabricated batch reconstruction. (A) Metadata of the collected nine human datasets and four mouse datasets. (B) Schematics of cell type label harmonization for the human (left) and mouse (right) datasets. (C) UMAP embeddings of human (left) and mouse (right) based on scVI integration, with original individuals as batches. For the human UMAP, cells from medulla and spinal cord are highlighted; for the mouse UMAP, cells from hindbrain and spinal cord are highlighted. (D) Schematics of fabricated batch label reconstruction.

**Supplementary Fig. 2.**
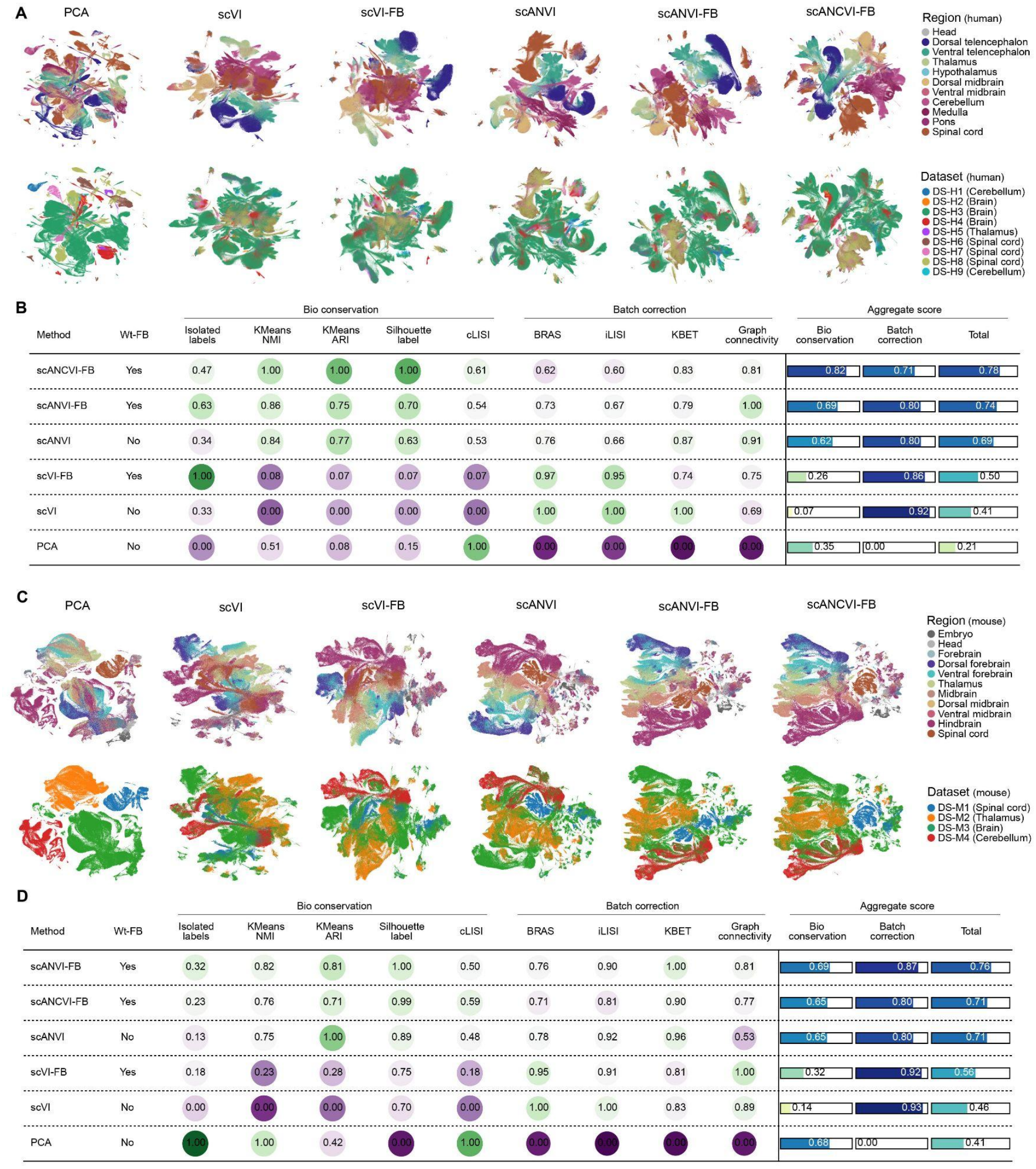
Benchmark of within-species dataset integration. (A) UMAP representations of the human datasets based on PCA and different integration approaches, colored by the harmonized regional label (top) and dataset (bottom). (B) scIB benchmark metrics of human dataset integration. (C) UMAP representations of the mouse datasets based on PCA and different integration approaches, colored by harmonized regional label (top) and dataset (bottom). (D) scIB benchmark metrics of mouse dataset integration.

**Supplementary Fig. 3.**
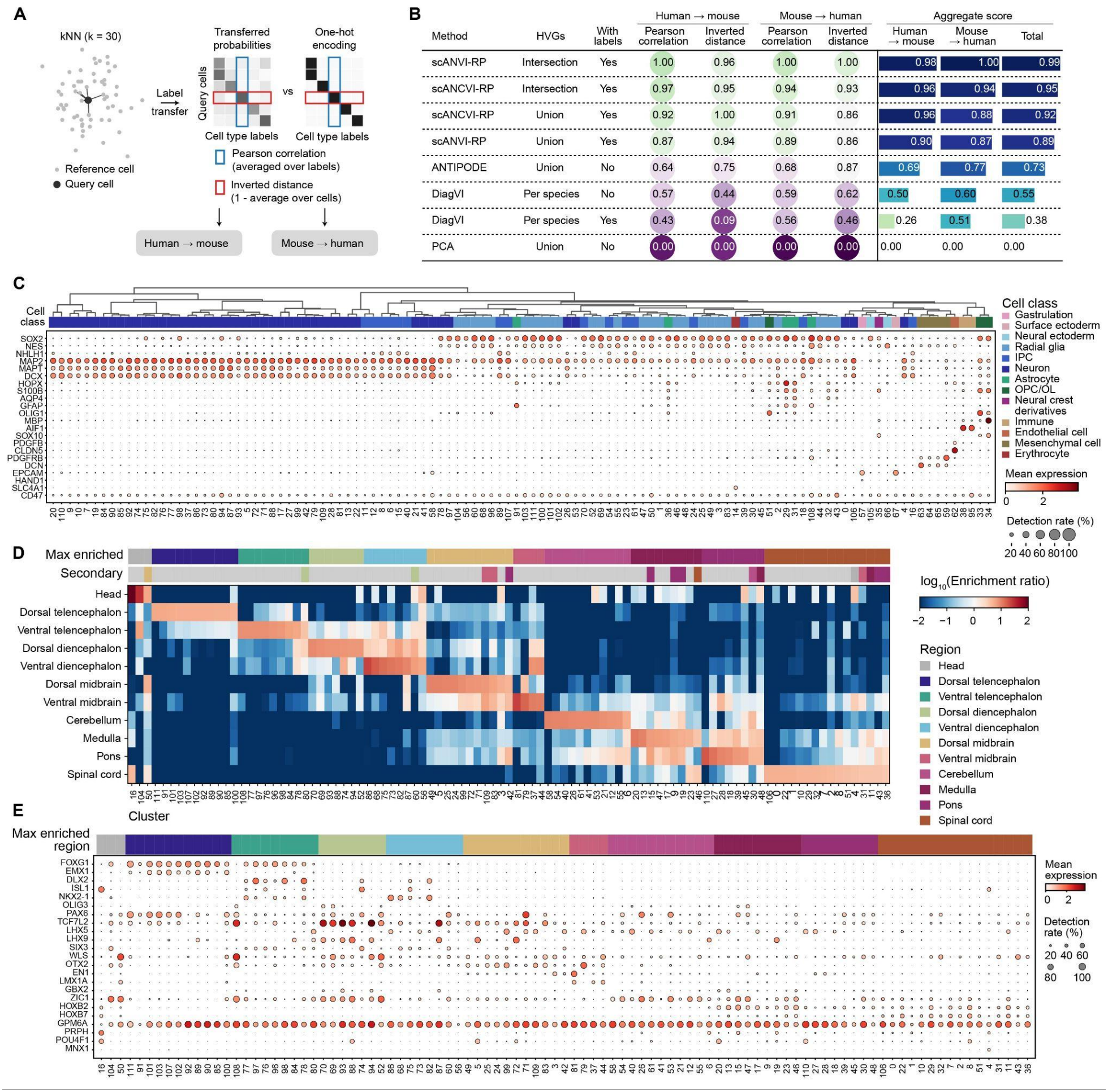
Cross-species integration and cell type annotation. (A) Schematic of metrics evaluating cross-species label transfer performance. (B) Cross-species label transfer performance. Metrics are min-max scaled across embeddings. (C) Dot plot shows expression of cell class markers across the cell clusters in the human-mouse integrated atlas. (D) Heatmap shows CNS region enrichment of the radial glia (RG), IPC, neuron and astrocyte cell clusters. (E) Dot plot shows expression of canonical CNS regional markers across the RG, IPC, neuron and astrocyte cell clusters.

**Supplementary Fig. 4.**
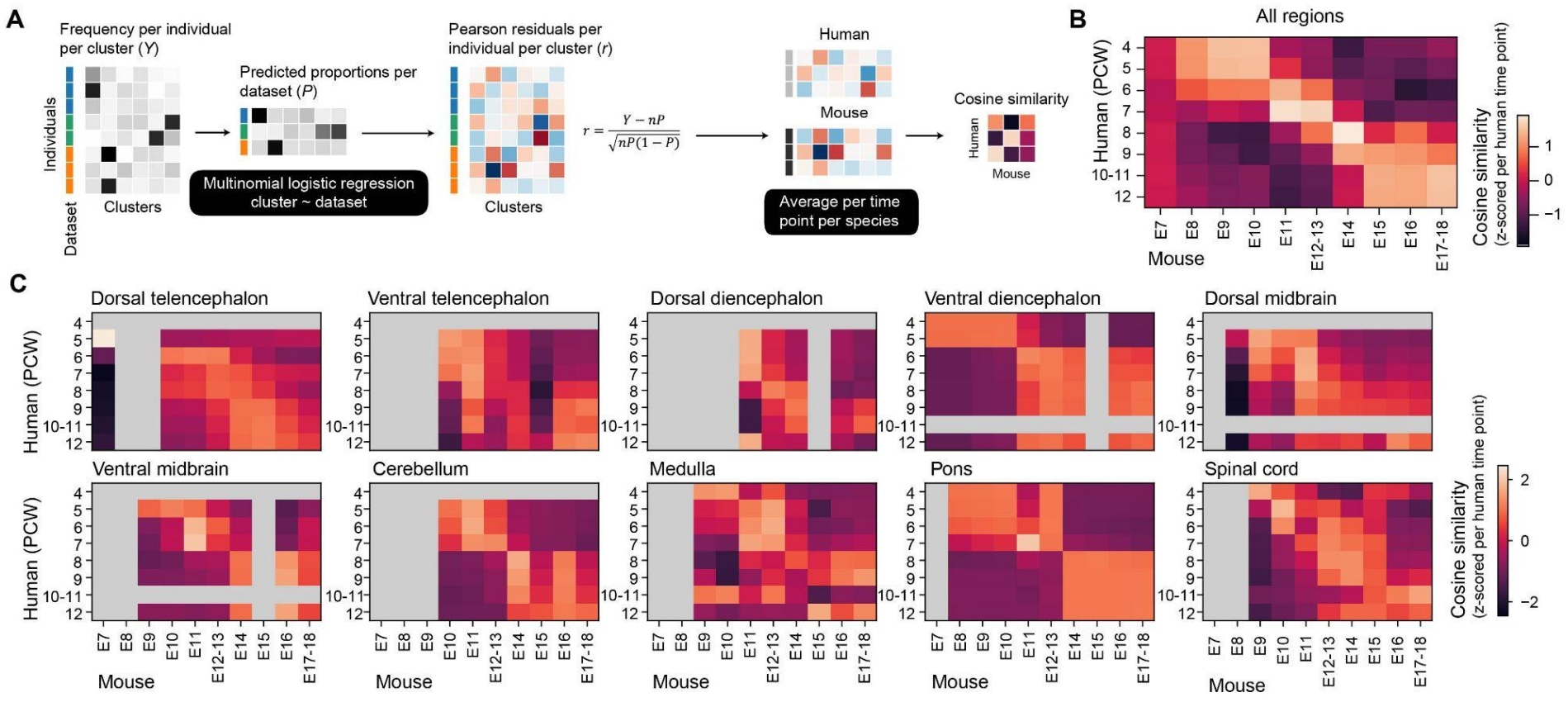
Developmental stage alignment considering sampling biases of datasets and different CNS regions. (A) Schematic of dataset sampling bias correction on cell type composition for the human-mouse stage alignment. (B) Heatmap of the cosine similarity (z-scored per human time point) between human (rows) and mouse (columns) time points on the dataset-corrected cell type composition patterns. (C) Heatmap of the cosine similarity (z-scored per human time point) between human (rows) and mouse (columns) time points per CNS region. For each region, only individuals with more than 200 cells are retained. Grey -no individual passing the threshold.

**Supplementary Fig. 5.**
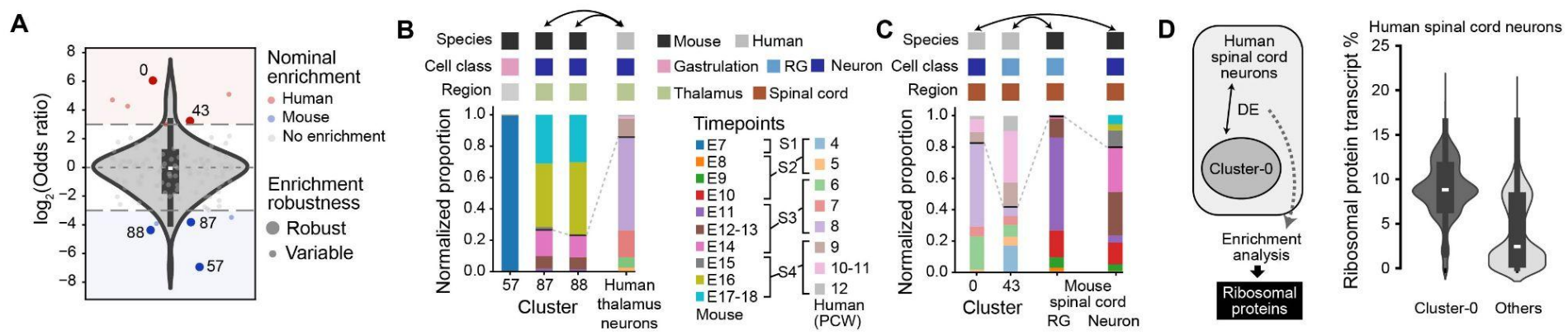
Characterization of species-enriched cell clusters. (A) Violin plot shows log2-transformed odds ratio per cell cluster of human-versus-mouse enrichment relative to the per-species cell number. Dashed lines indicate the threshold of nominal enrichment (| log2-transformed odds ratio| ≥3). Clusters with enrichment robust to leave-one-dataset-out analysis are highlighted and labeled. (B) Stacked bar plots show time point distribution of the cell clusters with robust enrichment in the mouse. The time point distribution of the human thalamus neurons is also shown for comparison. (C) Stacked bar plots show time point distribution of the cell clusters with robust enrichment in the human. The time point distribution of the mouse spinal cord RG and neurons are shown for comparison. (D) Ribosomal protein transcripts are found to be higher in cluster-0 human spinal cord neurons than other human spinal cord neurons (two-sided Wilcoxon’s rank sum test P<0.0001).

**Supplementary Fig. 6.**
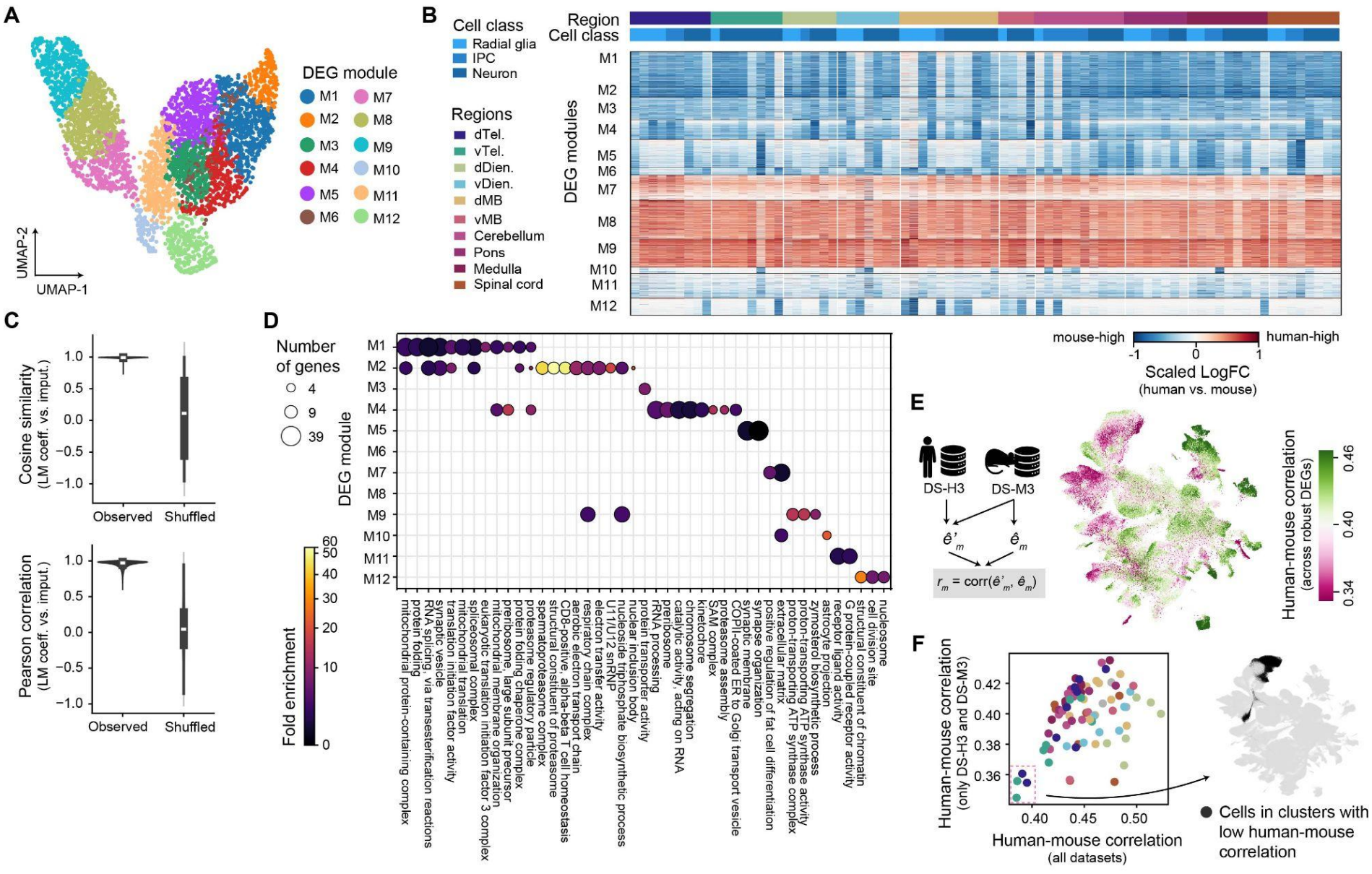
Transcriptomic difference and similarity between human and mouse cells. (A) UMAP representation of the robust DEGs identified between human and mouse, colored by the DEG modules. (B) Heatmap of the human-mouse differences (scaled log-transformed fold change) of the robust DEGs (rows) across neural cell clusters (columns). DEGs are grouped by DEG modules. The side bars on top show the assigned region and cell class per cluster. Legend abbreviations as in Fig. 3. (C) Violin plots show similarities (top: cosine similarity, bottom: Pearson correlation) between two human-mouse difference estimates per robust DEG: the linear regression model coefficient based estimates and the imputation-based estimates averaged by cell clusters. The shuffled estimates are based on random gene pairing of the two estimates. (D) Dot plot shows the representative Gene Ontology (GO) terms enriched in each robust DEG module. (E) UMAP embedding colored by the cell-level human-mouse correlation across robust DEGs based on DS-H3 and DS-M3. (F) Comparison of the imputation-based human-mouse correlation with either all the datasets or only DS-H3 and DS-M3 (left), which highlights cell clusters with low human-mouse correlation in both estimates (right).

**Supplementary Fig. 7.**
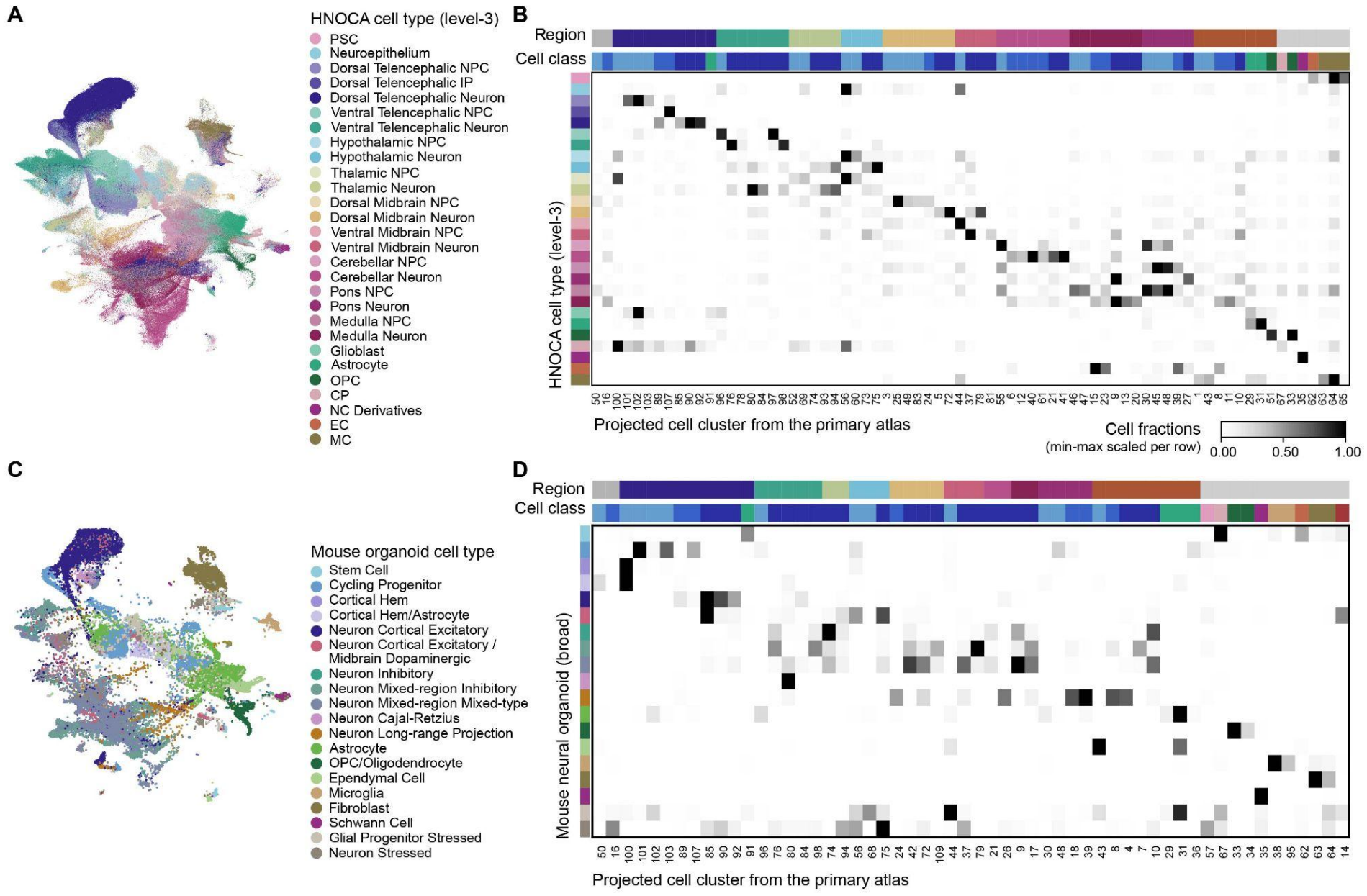
Projection and label transfer of neural organoid scRNA-seq datasets provide consistent annotations. (A) HNOCA data on the projected UMAP embedding, colored by the HNOCA cell type annotation (level-3). (B) Proportion of projected cell clusters (columns, only clusters with at least 5% of the cells of at least one cell type) for HNOCA cells in each HNOCA-annotated cell type (rows, only cell types with ≥100 cells). Each row is min-max scaled. Side bars show the HNOCA cell type (left, colored as in A), and the cell class and region of each cluster (top, colored as in Fig. 1I-J). (C) The mouse neural organoid atlas (MNO) on the projected UMAP embedding, colored by MNO broad cell type annotation. (D) Similar to (B) but for cell types in the MNO atlas.

**Supplementary Fig. 8.**
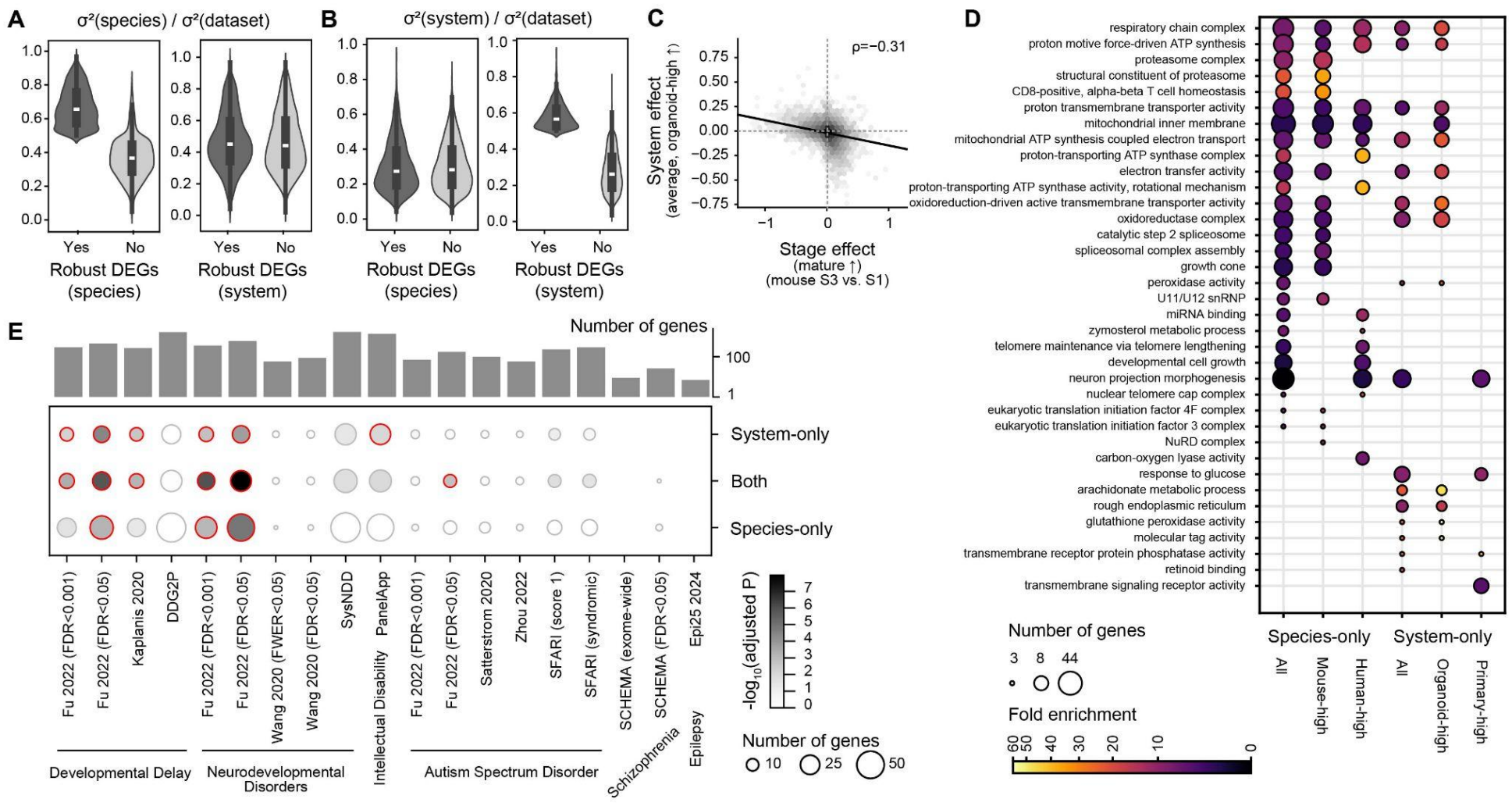
Comparison between human-mouse species effect and primary-organoid system effect. (A-B) Violin plots show the species-to-dataset variance ratio in the human-mouse comparison of primary tissue (A) and the system-to-dataset variance ratio in the primary-organoid comparison of human cells (B), with genes grouped by whether they are robust species DEGs (left) or robust system DEGs (right). Only genes tested in both comparisons are included (n = 11,847). (C) Average system effect (organoid vs. primary in human) against the stage effect estimated with only the mouse primary data (S3 vs. S1) per gene (n = 11,847). Darker shades represent more genes (in log scale). The solid line shows the linear fit. ρ -Spearman correlation. The most extreme 0.1% of values at each end of both axes are not shown. (D) Dot plot shows the representative Gene Ontology (GO) terms enriched in DEGs enriched in species-only and system-only effects. Dots are colored by fold enrichment, with sizes representing the number of genes. (E) Enrichment of neurodevelopmental disorder risk gene lists in DEGs with system-only effects, effects on both systems, and species-only effects. Dots are colored by Bonferroni-adjusted P values (EASE score), with sizes representing the number of overlapping genes. Red outlines indicate adjusted P < 0.01. The bar plot on top shows the number of genes per list among the genes tested in both comparisons (in log scale). FDR -false discovery rate; FWER -family-wise error rate.

## Supplementary Tables

**Supplementary Table 1**. Meta information of datasets and individuals

**Supplementary Table 2**. Differential expression analysis

**Supplementary Table 3**. Neurodevelopmental disorder risk gene lists

## Supplementary Data

**Supplementary Data 1.** The snapseed marker hierarchies for human and mouse

