## Supplementary Data 1 for "A human–mouse cell atlas reveals conserved and divergent programs of early brain development recapitulated in organoids": snapseed_human.yaml

```
# Brain cell types and markers
neural_progenitor_cell:
  marker_genes: [SOX2, VIM, NES]
  subtypes: 
    telencephalic_npc:
      marker_genes: [FOXG1, EMX1, DLX2]
      subtypes: 
        dorsal_npc:
          marker_genes: [EMX1]
        ventral_npc:
          marker_genes: [DLX2]
    nontelencephalic_npc:
      marker_genes: [WLS, ATOH1]
      subtypes:
        diencephalic_npc:
          marker_genes: [WNT4, OLIG3, SIX3, FEZF1]
          subtypes: 
            hypothalamic_npc:
              marker_genes: [SIX3, NKX2-1, FEZF1]
            thalamic_npc:
              marker_genes: [OLIG3, WNT4]
        mesencephalic_npc:
          marker_genes: [OTX2, PAX7, EN1]
        retinal_npc:
          marker_genes: [VSX2]
        rhombencephalic_npc:
          marker_genes: [CYP26A1, HOXA2, HOXB2, TFAP2A, TFAP2B] 
          subtypes: 
            cerebellar_npc:
              marker_genes: [UNC5C, CYP26A1, TFAP2A, TFAP2B]
            pons_npc:
              marker_genes: [GPC6, BCAN]
            medullary_npc:
              marker_genes: [HOXB2, HOXD3, HOXA3]
    spinal_cord_npc:
      marker_genes: [HOXB7]
intermediate_progenitor_cell:
  marker_genes: [NHLH1]
  subtypes:
    telencephalic_ipc:
      marker_genes: [FOXG1, EMX1, DLX2]
      subtypes: 
        dorsal_ipc:
          marker_genes: [EMX1]
        ventral_ipc:
          marker_genes: [DLX2]
    nontelencephalic_ipc:
      marker_genes: [WLS]
      subtypes:
        diencephalic_ipc:
          marker_genes: [WNT4, OLIG3, SIX3, FEZF1]
          subtypes: 
            hypothalamic_ipc:
              marker_genes: [SIX3, NKX2-1, FEZF1]
            thalamic_ipc:
              marker_genes: [OLIG3, WNT4]
        mesencephalic_ipc:
          marker_genes: [OTX2, PAX7, EN1]
        retinal_ipc:
          marker_genes: [VSX2]
        rhombencephalic_ipc:
          marker_genes: [CYP26A1, HOXA2, HOXB2, TFAP2A, TFAP2B] 
          subtypes: 
            cerebellar_ipc:
              marker_genes: [UNC5C, CYP26A1, TFAP2A, TFAP2B]
            pons_ipc:
              marker_genes: [GPC6, BCAN]
            medullary_ipc:
              marker_genes: [HOXB2, HOXD3, HOXA3]
    spinal_cord_ipc:
      marker_genes: [HOXB7]
neuron:
  marker_genes: [STMN2, DCX, MAPT]
  subtypes:
    excitatory_neuron:
      marker_genes: [SLC17A7, SLC17A6, EMX1, NEUROD6]
      subtypes:
        telencephalic_excitatory_neuron:
          marker_genes: [FOXG1, EMX1, SLC17A7]
          subtypes:
            deeper_layer_cortical_excitatory_neuron:
              marker_genes: [BCL11B]
            upper_layer_cortical_excitatory_neuron:
              marker_genes: [SATB2]
        non_telencephalic_excitatory_neuron:
          marker_genes: [SLC17A6]
          subtypes:
            diencephalic_excitatory_neuron:
              marker_genes: [TCF7L2, PITX2]
              subtypes: 
                hypothalamic_excitatory_neuron:
                  marker_genes: [PITX2]
                thalamic_excitatory_neuron:
                  marker_genes: [TCF7L2]
            mesencephalic_excitatory_neuron:
              marker_genes: [BARHL2, TFAP2D]
            rhombencephalic_excitatory_neuron:
              marker_genes: [TFAP2A, EBF1, EOMES, RORB, HOXA2, HOXB2, HOXD3, HOXA3]
              subtypes:
                cerebellar_excitatory_neuron:
                  marker_genes: [UNCX, INSM1, UNC5C, EBF1, EOMES, RORB]
                pons_excitatory_neuron:
                  marker_genes: [ROBO1, NEGR1]
                medullary_excitatory_neuron:
                  marker_genes: [HOXB2, HOXD3, HOXA3]
            spinal_cord_excitatory_neuron:
              marker_genes: [HOXB7]
    inhibitory_neuron:
      marker_genes: [GAD1, GAD2, SLC32A1]
      subtypes:
        telencephalic_inhibitory_neuron:
          marker_genes: [FOXG1, DLX2]
          subtypes:
            ventral_inhibitory_neuron:
              marker_genes: [DLX2, DLX5]
              subtypes:
                mge_inhibitory_neuron:
                  marker_genes: [NKX2-1]
                lge_inhibitory_neuron:
                  marker_genes: [ISL1]
                cge_inhibitory_neuron:
                  marker_genes: [NR2F1]
        non_telencephalic_inhibitory_neuron:
          marker_genes: [LHX5, LHX1] 
          subtypes:
            diencephalic_inhibitory_neuron:
              marker_genes: [TCF7L2, ISL1]
              subtypes:
                hypothalamic_inhibitory_neuron:
                  marker_genes: [ISL1]
                thalamic_inhibitory_neuron:
                  marker_genes: [DLX1, DLX5]
            mesencephalic_inhibitory_neuron:
              marker_genes: [OTX2]
            rhombencephalic_inhibitory_neuron:
              marker_genes: [SKOR2, HOXA2, HOXB2, CA8, LAMP5]
              subtypes:
                cerebellar_inhibitory_neuron:
                  marker_genes: [CA8, TFAP2A, SKOR2, UNC5C]
                medullary_inhibitory_neuron:
                  marker_genes: [HOXB2, HOXD3, HOXA3, LAMP5]
                pons_inhibitory_neuron:
                  marker_genes: [ROBO1, NEGR1]
        spinal_cord_inhibitory_neuron:
          marker_genes: [HOXB7]
choroid_plexus_epithelium:
  marker_genes: [TTR]
astrocyte:
  marker_genes: [GFAP, AQP4]
oligodendrocyte_lineage:
  marker_genes: [OLIG1, MBP]
  subtypes:
    oligodendrocyte_precursor_cell:
      marker_genes: [OLIG1]
    mature_oligodendrocyte:
      marker_genes: [MBP]
microglia:
  marker_genes: [AIF1]
vascular_endothelial_cell:
  marker_genes: [CLDN5]
mesenchymal_cell:
  marker_genes: [DCN]
neural_crest:
  marker_genes: [SOX10]
pns_neurons:
  marker_genes: [PRPH]
erythrocyte:
  marker_genes: [HBG1]
```
